# Separase coordinates nuclear envelope remodelling and lipid homeostasis during mitosis

**DOI:** 10.64898/2026.12.17.774744

**Authors:** Malina Carmina Ilinca, David Vaquero, Pawel Lysyganicz, José-Antonio Rodriguez-Rodriguez, Symeon Siniossoglou, Ethel Queralt

## Abstract

Mitotic chromosome segregation depends on dynamic changes in cellular membranes to accommodate nuclear division. In budding yeast, a model of closed mitosis in which nuclear envelope (NE) expansion is required for chromosome segregation, the mechanisms coordinating membrane growth with mitotic progression remain poorly understood. Although separase is best known for initiating anaphase through cohesin cleavage, we identified it as a key regulator of NE dynamics by controlling the conserved lipin phosphatidate phosphatase Pah1. A genetic suppressor screen of the temperature-sensitive *esp1-2* mutant revealed that loss of Pah1 function partially compensated for separase deficiency, whereas increased Pah1 activity exacerbated separase mutant phenotypes, indicating that separase functionally antagonised Pah1. Consistent with this genetic interaction, separase-deficient cells accumulate excess lipid droplets and exhibit severe defects in mitotic NE elongation. Mechanistically, separase promotes mitotic phosphorylation and inhibits Pah1 through the Cdk1-Cdc14 regulatory axis. Mitotic phosphorylation of Pah1 correlated with NE elongation, whereas phosphatase-mediated dephosphorylation accompanied mitotic exit and termination of membrane growth. Together, our work uncovered an unexpected function for separase as an integrator of chromosome segregation and lipid metabolic pathways, coordinating anaphase progression with nuclear envelope dynamics.

## Introduction

Faithful chromosome segregation requires the coordinated execution of multiple cellular processes during mitosis. In addition to sister chromatid disjunction, cells must reorganise their cytoskeleton, redistribute organelles, remodel nuclear architecture, and ensure proper partitioning of cellular membranes. While the molecular machinery controlling chromosome segregation has been extensively characterised, little is known about how mitotic regulators coordinate these structural and metabolic events to support cell division.

Nuclear membrane segregation during mitosis in *Saccharomyces cerevisiae* is a tightly regulated process that ensures faithful partitioning of the nucleus between mother and daughter cells while maintaining nuclear envelope (NE) integrity. In budding yeast, the NE does not disassemble during mitosis; instead, it undergoes significant expansion to accommodate the duplication of the genome. This expansion is initiated in metaphase and becomes pronounced during anaphase as the nucleus elongates along the mitotic spindle axis (Arnone et al., 2013; Meseroll & Cohen-Fix, 2016; Wang et al., 2016). Despite the importance of this process, the cell cycle pathways driving NE elongation remain incompletely understood.

Nuclear envelope growth is closely linked to lipid metabolism. During mitosis, increased membrane biogenesis requires elevated phospholipid (PL) synthesis, which depends on the availability of phosphatidic acid (PA), a central intermediate in glycerolipid metabolism (Samardak et al., 2024). PA levels increase as a result of enhanced de novo fatty acid (FA) synthesis, which supports the production of PLs essential for membrane expansion (Barbosa et al., 2015; Pascual & Carman, 2012). In budding yeast, the conserved lipin family member Pah1 acts as a key metabolic switch by converting PA into diacylglycerol (DAG) (Han et al., 2006; Stukey et al., 2024). Through this activity, Pah1 determines whether lipids are channelled toward phospholipid synthesis and membrane production or diverted toward triacylglycerol (TAG) storage in lipid droplets. Consequently, Pah1 plays a fundamental role in controlling nuclear membrane homeostasis.

Pah1 activity is regulated by a complex phosphorylation network that integrates metabolic and cell-cycle signals. Kinases such as Pho85-Pho80, Cdk1, PKA, Rim11, and TORC1 maintain Pah1 in a phosphorylated and inactive state, thereby promoting phospholipid synthesis and membrane expansion (Khondker et al., 2022; Kwiatek et al., 2019). Conversely, dephosphorylation by the Nem1-Spo7 phosphatase complex promotes its translocation to the NE, where it becomes active and converts PA into DAG, redirecting lipid flux toward TAG synthesis (Karanasios et al., 2010; Santos-Rosa et al., 2005). Mutants lacking Pah1, Nem1, or Spo7 display excessive nuclear membrane proliferation and develop severe alterations in nuclear morphology, highlighting the central importance of this enzyme in NE regulation (Santos-Rosa et al., 2005; Webster et al., 2010; Witkin et al., 2012). Previous studies have demonstrated that Cdk1-dependent inhibition of Pah1 contributes to mitotic nuclear envelope expansion, suggesting that Pah1 may serve as an important interface between cell cycle progression and membrane biogenesis (Santos-Rosa et al., 2005). However, the upstream mitotic regulators responsible for coordinating Pah1 activity with anaphase progression remain largely unknown.

In mammals, lipin orthologues (LPIN1-3) govern similar processes (Donkor et al., 2007; Péterfy et al., 2001), and their dysfunction is linked to metabolic disorders, including lipodystrophy, insulin resistance, and peripheral neuropathy (Nadra et al., 2008; Péterfy et al., 2001; Reue & Wang, 2019; Wiedmann et al., 2007). During mitotic exit, human cells reassemble NE from vesicular membranes in a process regulated by Cdk1 inactivation (De Magistris & Antonin, 2018), paralleling yeast mechanisms despite differences in mitotic strategies.

Separase is an evolutionarily conserved cysteine protease best known for triggering anaphase onset through cleavage of the cohesin complex (Kumar, 2017). Beyond its canonical role in sister chromatid separation, separase participates in multiple aspects of mitotic progression, including Cdc14 activation (Calabria et al., 2012; Játiva et al., 2019; Queralt et al., 2006; Queralt & Uhlmann, 2008; Stegmeier et al., 2002; Sullivan & Uhlmann, 2003), spindle elongation and stabilisation (Higuchi & Uhlmann, 2005; Nagao & Yanagida, 2006), and spindle pole body duplication (Baum et al., 1988). Furthermore, it plays a role in DNA repair (Mcaleenan et al., 2012; Nagao et al., 2004; Sun et al., 2009), rDNA condensation and resolution (D’Amours et al., 2004; Sullivan et al., 2004), Ty1 element retrotransposition (Ho et al., 2015), and apoptosis (Yang et al., 2008). These diverse functions suggest that separase acts as a master regulator of mitosis, coordinating chromosome segregation with other cellular events required for successful cell division. Despite its central role in mitotic control, a direct connection between separase and nuclear envelope morphogenesis has not been previously established.

Here, we identify a previously uncharacterised role for separase in the regulation of nuclear membrane elongation during mitosis. Through a genetic suppressor screen, we identified yeast lipin Pah1 as a functional separase antagonist. We show that separase is both necessary and sufficient to promote anaphase nuclear envelope elongation, and that loss of Pah1 activity partially compensates for separase deficiency. Separase contributes to the mitotic phosphorylation program that inhibits Pah1 function. This inactivation triggers a phospholipid synthesis pulse that supports the elongation of the nuclear membrane during mitosis. Subsequently, Cdc14-dependent dephosphorylation restores Pah1 activity, limiting membrane growth during mitotic exit. Our findings reveal a mechanism by which separase coordinates the mechanical events of anaphase with lipid metabolism to supply the membrane material required for nuclear envelope remodelling, thereby linking proteolytic chromosome segregation to metabolic support for NE membrane biogenesis.

## Results

### A genetic screen identifies Pah1 as a functional separase antagonist

In order to investigate the functions of separase (Esp1 in yeast) and its regulatory mechanisms, we conducted a genetic screen to isolate spontaneous suppressors of the temperature-sensitive *esp1-2* mutant allele (Vaquero-Pelaz et al., 2026). This analysis identified a mutation in *PAH1* (*pah1-E183K*) as a suppressor of separase deficiency.

To establish that *pah1-E183K* was the causative mutation, the suppressor strain was subjected to three backcrosses with a wild-type strain. Tetrad analysis confirmed the co-segregation of the suppressor phenotype with the *pah1-E183K* mutation. Furthermore, growth assays indicated that the *pah1-E183K* mutation partially restored the growth defect of *esp1-2* cells at a semi-restrictive temperature. As depicted in Fig. 1a, *esp1-2 pah1-E183K* cells showed enhanced growth compared to the *esp1-2* mutant at 27 °C, although no growth was observed at 37 °C. These findings indicate that the *pah1-E183K* mutation partially suppressed the *esp1-*2 growth defect. The E183 residue (mutated in *pah1-E183K*) is invariant in mice and humans (Fig. 1b). Substitution with lysine (E183K) might introduce steric clashes and charge disruption, likely impairing Pah1 folding and function.

**Figure 1.**
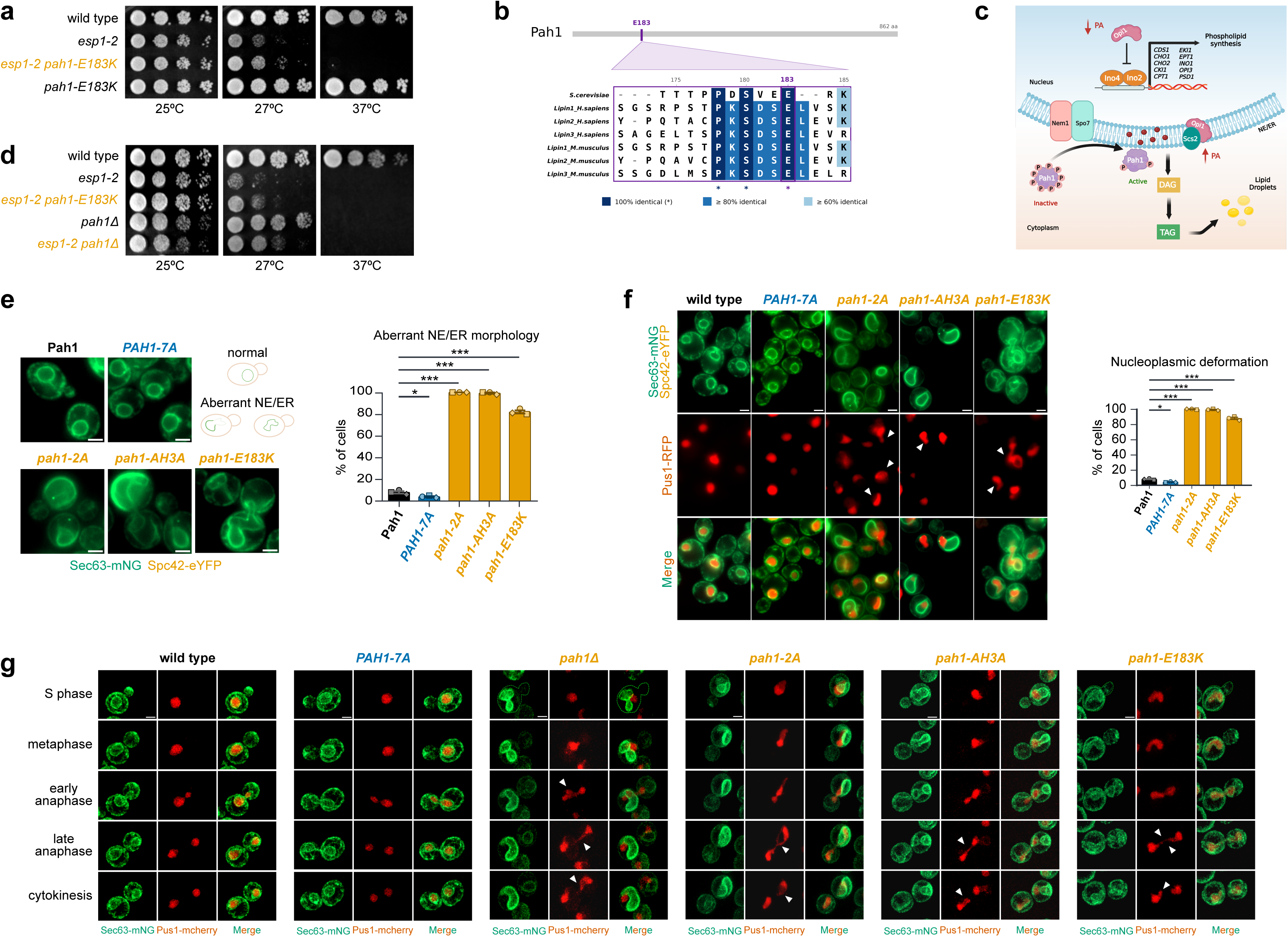
The *pah1-E183K* mutation results in a partial reduction of Pah1 activity. Serial dilutions (1/10) of the indicated cells were spotted on YPD or selective minimal medium plates and grown at 25 °C, 27 °C, or 37 °C for 2–3 days. (**a**) The *pah1-E183K* mutation partially suppresses the thermosensitive phenotype of the *esp1-2* mutant allele at semi-restrictive (27 °C) temperature. Strains WT (Y699), *esp1-2* (Y582), *esp1-2 pah1-E183K* (Y1693) and *pah1-E183K* (Y1699). (**b**) Residue E183 is conserved. Alignment of *S. cerevisiae* Pah1 with human and mouse Lipin1–3. E183 is boxed, and asterisks mark 100% identical residues. Residues are shaded according to the percentage of identity across the sequences shown (100%, ≥80%, and ≥60% identical). (**c**) Schematic representation of the role of PA in the activation of the Pah1 phosphatase and in the transcriptional regulation of phospholipid biosynthesis genes at the endoplasmic reticulum/nuclear envelope (ER/NE) membrane. (**d**) Deletion of *PAH1* partially rescues *esp1-2* growth defects at semi-restrictive temperature. Strains WT (W303), *esp1-2* (E582), *esp1-2 pah1-E183K* (Y1693), *pah1Δ* (Y2239) and *esp1-2 pah1Δ* (Y2240). (**e**) Aberrant NE/ER morphology in *pah1-E183K* cells. Nuclear membrane morphology was analysed in *pah1Δ* cells expressing *SEC63*-mNeonGreen (Sec63-mNG) and *SPC42*-eYFP transformed with plasmids carrying the indicated *PAH1* alleles. Strains *PAH1* (Y2328), *PAH1-7A* (Y2329), *pah1-2A* (Y2330), *pah1-AH3A* (Y2332) and *pah1-E183K* (Y2333). Representative images and quantification of aberrant NE/ER morphology are shown. Scale bar, 2 μm. At least 100 cells were scored for each strain and biological replicate. Each data point represents one independent biological replicate (n = 3); bars show the mean ± SEM. Differences between each mutant and the Pah1 control were evaluated using one-way ANOVA, followed by Dunnett’s multiple comparisons test. Statistical significance: ***p<0.001. (**f**) Nucleoplasmic morphology is altered in Pah1 loss-of-function mutants. *pah1Δ* cells expressing *SEC63-*mNG*, SPC42-eYFP,* and *PUS1-*RFP (nucleoplasmic marker) were transformed with YCplac33 plasmids carrying wild-type *PAH1* (Y2356) or the *PAH1-7A* (Y2357), *pah1-2A* (Y2366), *pah1-AH3A (Y2367),* and *pah1-E183K* (Y2368) alleles. Cells were grown in synthetic minimal medium to exponential phase, and asynchronous cultures were analysed by epifluorescence microscopy. The percentage of cells with nucleoplasmic deformation (white arrowheads) is shown. At least 100 cells were scored for each strain and biological replicate. Each data point represents one independent biological replicate (n = 3); bars show the mean ± SEM. Differences between each mutant and the WT were evaluated by one-way ANOVA followed by Dunnett’s multiple comparisons test. Statistical significance: ***p<0.001. (**g**) Dynamics of nuclear envelope and nucleoplasmic morphology from S phase through cytokinesis. *pah1Δ* cells expressing *SEC63-*mNG were co-transformed with plasmids carrying *PUS1-*mCherry (nucleoplasmic marker) and the indicated *pah1* alleles or the empty vector. The strains *PAH1* (Y2358), *PAH1-7A* (Y2359), *pah1Δ* (Y2378), *pah1-2A* (Y2364), *pah1-AH3A* (Y2360), and *pah1-E183K* (Y2361) were grown in synthetic minimal medium to the exponential phase and imaged by live-cell confocal fluorescence microscopy using an Airyscan 2 detector, with images acquired every 4 min. White arrowheads indicate nucleoplasmic deformations. Images are representative of at least three independent experiments. Scale bar, 2 μm. Source data are available for this figure: SourceData F1.

Because Pah1 is the major yeast lipin that controls the balance between phospholipid synthesis and lipid storage (Fig. 1c), we investigated whether the suppression reflected reduced Pah1 activity. Consistent with this hypothesis, deletion of *PAH1* rescued *esp1-2* growth at semi-restrictive temperature (27 °C) (Fig. 1d), suggesting that the *E183K* mutation is a loss-of-function allele. Likewise, two independent loss-of-function alleles, *pah1-D398A-D400A* (catalytically inactive, hereafter *pah1-2A*) (Han et al., 2007) and *pah1-AH3A* (unable to bind the nuclear membrane) (Karanasios et al., 2010), restored viability of *esp1-2* cells (Fig. S1a), whereas the constitutively active allele *PAH1-7A* (O’Hara et al., 2006) failed to do so (Fig. S1a). These findings confirm that *esp1-*2 exhibited positive genetic interactions with *pah1* loss-of-function mutants.

Conversely, increased Pah1 activity produced the opposite phenotype. Overexpression of wild-type *PAH1* impaired the growth of *esp1-2* cells (Fig. S1b), and overexpression of *PAH1-7A* caused an even stronger defect.

Additional support for the functional antagonism between separase and Pah1 was obtained from the upstream regulators of the Pah1 pathway (Fig. 1c). Deletion of *NEM1*, which activates Pah1 through dephosphorylation, also suppressed the growth defects of *esp1-2* cells (Fig. S1c). In contrast, overexpression of the phospholipid biosynthesis repressor Opi1 (Wagner et al., 1999) exacerbated the growth defects of *esp1-2* cells (Fig. S1d).

Collectively, these genetic interactions indicate that separase and Pah1 function antagonistically. Conditions that reduce Pah1 activity improve the growth of separase-deficient cells, whereas conditions that increase Pah1 activity aggravate separase defects, suggesting that the inhibition of Pah1 is an important component of separase function during mitosis.

### *pah1-E183K* phenocopies defects in nuclear membrane dynamics

To understand how reduced Pah1 activity suppresses separase deficiency, we first characterised the newly isolated *pah1-E183K* allele. The phosphatidate activity of Pah1 is essential for lipid droplet (LD) biogenesis (Adeyo et al., 2011), and in *pah1Δ* mutants, there is a significant reduction in TAG synthesis (Han et al., 2006). Consequently, we investigated LD formation in *pah1-E183K* cells. Exponentially growing cells were stained with the fluorescent dye BODIPY and visualised using epifluorescence microscopy (Fig. S2a). In the loss-of-function mutants, *pah1-AH3A* and *pah1-2A*, there was a reduction in average LD area of 62% and 72%, respectively (Fig. S2b). The *pah1-E183K* mutant showed a 22% reduction in LD area (Fig. S2b), indicating partial impairment of Pah1 activity. For a more precise quantification of LD formation, the AI-based software Arivis Pro was employed. This tool enabled us to quantify both the number of LDs per cell and the size of each LD (Fig. S2b). The *pah1-E183K* mutant displayed a significant reduction in the number of LDs per cell, although the LDs were larger in size. Similar results were observed in the post-diauxic shift (PDS) phase, where LD formation was more abundant (Fig. S2c-d). Together, these results demonstrate decreased LD formation in the *pah1-E183K* mutant, indicating partial impairment of Pah1 function.

Pah1-deficient cells accumulate PA and undergo excessive membrane proliferation (Han et al., 2007; Santos-Rosa et al., 2005). Given the membrane defects associated with Pah1 deficiency, we aimed to characterise the nuclear envelope abnormalities in the *pah1-E183K* mutant using the ER reporter protein Sec63-mNeonGreen (Sec63-mNG). Exponentially growing cells were visualised *in vivo*, and defects on the nuclear membrane were quantified (Fig. 1e). In control and *PAH1-7A* cells, the nuclear envelope was spherical. In contrast, *pah1-E183K* cells showed abnormal ER/NE structures similar to those observed in established loss-of-function mutants (*pah1-AH3A* and *pah1-2A*), indicating nuclear envelope defects typically associated with Pah1 deficiency (Fig. 1e). Analysis using a phosphatidic acid biosensor (Romanauska & Köhler, 2018) further revealed increased PA accumulation at the nuclear membrane, confirming defective PA-to-DAG conversion (Fig. S2e).

Visualisation of the nucleoplasmic marker Pus1-RFP in asynchronous cultures revealed extensive nuclear deformations in loss-of-function mutants, *pah1-AH3A, pah1-2A,* and *pah1-E183K*, including nucleoplasmic projections and irregular nuclear contours (Fig. 1f). Time-lapse confocal microscopy of asynchronous cultures demonstrated that these abnormalities persisted throughout the cell cycle and frequently resulted in incomplete nuclear partitioning during anaphase (marked with arrows). In wild-type and *PAH1-7A* strains, the nuclear membrane elongated during anaphase, enclosing the nuclear content and maintaining nuclear sphericity throughout the cell cycle (Fig. 1g). However, in loss-of-function mutants, the nucleoplasmic signal lost its sphericity, and the nuclear membrane failed to fully enclose the nucleoplasm, leading to membrane proliferation and subsequent cytoplasmic material phagocytosis, as previously reported for *pah1Δ* mutants (Romanauska & Köhler, 2018; Santos-Rosa et al., 2005).

To explore the possible direct function of Pah1 in mitotic regulation, we studied the mitotic progression of *pah1Δ* cells in a wild-type background. Wild-type and *pah1Δ* cells were synchronised at the metaphase-anaphase transition through the expression of *CDC20* under the control of the galactose-inducible promoter (*GAL1-CDC20*). Cells were arrested in metaphase by Cdc20 depletion and synchronously released into anaphase by adding galactose to the culture medium. Throughout the experiment, the analysis of Cdc14 release and spindle elongation demonstrated that, in wild-type cells, Cdc14 release occurs concurrently with spindle elongation (Fig. S3a). Although *pah1Δ* cells completed spindle elongation and progressed through mitosis, they exhibited delayed cell cycle progression, curved spindles, and defective nuclear segregation, with lagging DNA masses. Similar phenotypes were observed in *pah1-E183K* mutant cells (Fig. S3b).

In summary, the *pah1-E183K* mutation results in partial loss of Pah1 function, leading to defects in lipid droplet formation, altered nuclear membrane morphology, and PA accumulation in the nuclear envelope.

### Separase regulates nuclear envelope elongation during mitosis

Considering that Pah1-dependent lipid metabolism is crucial for supplying phospholipids required for nuclear membrane formation and that the absence of Pah1 activity partially rescues the growth defects of separase mutants, we analysed the consequences of Pah1 deficiency on mitotic progression. For this analysis, *esp1-2* and *esp1-2 pah1Δ* cells were grown at 25 °C until they reached the exponential phase and then arrested in metaphase for three hours by depleting Cdc20. The cultures were subsequently incubated at 33 °C to inactivate separase before being synchronously released into anaphase. Samples were collected at five-minute intervals, and mitotic spindle elongation and Cdc14 release from the nucleolus were assessed via indirect immunofluorescence. DNA content was measured by flow cytometry to determine chromosome segregation, allowing us to establish when cells enter a new round of cell division.

The *esp1-2* mutant showed defects in mitotic spindle elongation, Cdc14 release from the nucleolus, and nuclear segregation, as previously observed (Queralt et al., 2006) (Fig. 2a). Deletion of *PAH1* partially restored spindle elongation, Cdc14 release, and chromosome segregation in *esp1-2* cells, supporting the genetic evidence that reduced Pah1 function bypasses some of the consequences of separase dysfunction. This is consistent with the hypothesis that separase inhibits Pah1 activity to drive nuclear membrane elongation during anaphase.

**Figure 2.**
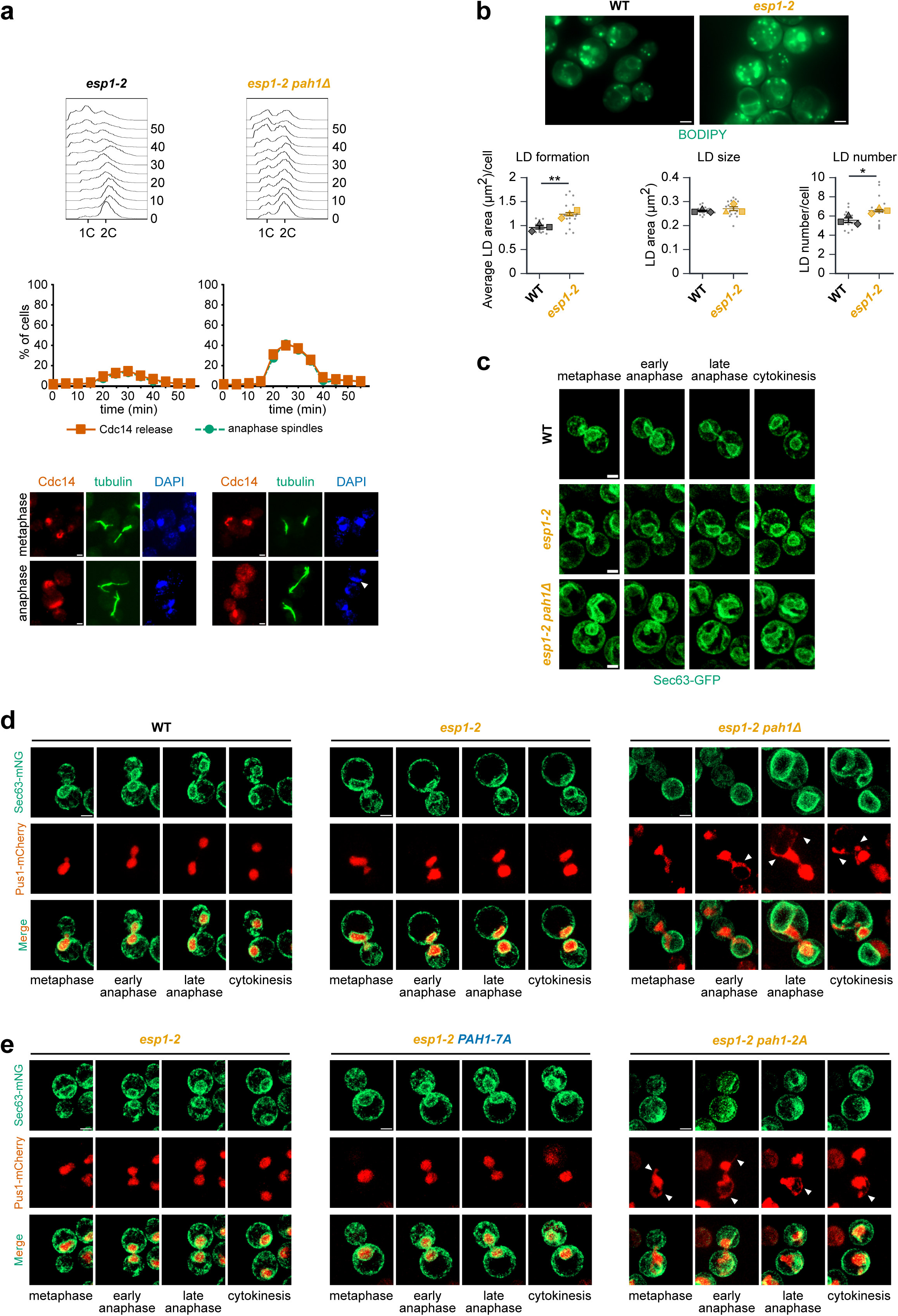
Separase-deficient cells exhibit impaired NE/ER anaphase elongation. (**a**) The *esp1-2 pah1Δ* double mutant partially restores the three major mitotic processes regulated by separase. The strains *esp1-2* (Y1686) and *esp1-2 pah1Δ* (Y2030) were synchronised at the metaphase-to-anaphase transition by *CDC20* depletion. Cells were arrested in metaphase for 3 h at 25°C and incubated for 3 h at 33 °C before release into anaphase. DNA content was assessed using flow cytometry. Spindle elongation and Cdc14 release from the nucleolus were observed by indirect immunofluorescence (tubulin, green; Cdc14, red; DNA, blue). At least 100 cells were scored at each time point (orange squares, Cdc14 release; green circles, anaphase spindles). White arrowheads indicate defects in DNA segregation during mitosis. Results are representative of at least three independent experiments. Scale bar, 2 μm. (**b**) Loss of separase activity leads to an increase in LD accumulation. Cells from WT (Y2349) and *esp1-2* (Y2353) strains were grown at 25 °C in minimal medium to exponential phase, separase was inactivated for 4 h at 33 °C and LDs were examined after BODIPY 493/503 staining by epifluorescence microscopy. Quantification of LD formation, LD size, and LD number was performed as described in the Materials and Methods. Each data point represents one independent biological replicate (n = 3), and means and SEMs are shown. Differences between *esp1-2* and the WT were evaluated by a two-sided Welch’s t-test. Statistical significance: *p<0.05; **p<0.01. (**c**). Inactivation of separase impaired anaphase ER/NE elongation. Cells from WT (Y2073), *esp1-2* (Y2071) and *esp1-2 pah1Δ* (Y2148) expressing *SEC63-GFP* were arrested in metaphase by Cdc20 depletion for 3 h and separase was inactivated for a further 3 h at 33 °C before the release into anaphase. Cells were imaged by live-cell confocal fluorescence microscopy. Images are representative of at least three independent experiments. Scale bar, 2 μm. (**d**) Loss of *PAH1* partially restores nuclear membrane elongation in the *esp1-2* mutant. Cells from WT (Y2358), *esp1-2* (Y2323) and *esp1-2 pah1Δ* (Y2379) expressing *SEC63-*mNeonGreen were transformed with the pRS313 plasmid carrying *PUS1-*mCherry and cultured in synthetic minimal medium to exponential phase. Subsequently, separase was inactivated for 4 h at 33 °C and asynchronous cultures were imaged by live-cell confocal fluorescence microscopy using an Airyscan 2 detector, with images acquired every 4 min. White arrowheads indicate nucleoplasmic deformations. Images are representative of at least three independent experiments. Scale bar, 2 μm. (**e**) Loss-of-function *pah1* allele combined with the *esp1-2* allele cause severe nuclear deformation. *esp1-2 pah1Δ* cells expressing *SEC63*-mNeonGreen were transformed with the pRS313 plasmid carrying *PUS1-*mCherry and with YCplac111 plasmids expressing *PAH1-7A* (Y2324) or *pah1-2A* (Y2325). *esp1-2* (Y2323) cells are shown as control. Cells were grown and imaged as in d. White arrowheads indicate nucleoplasmic deformations. Images are representative of at least three independent experiments. Scale bar, 2 μm. Source data are available for this figure: SourceData F2.

To assess whether separase influences lipid homeostasis, we analysed lipid droplet (LD) formation in *esp1-2* cells during exponential growth. Inactivation of separase resulted in a significant increase in the average LD area per cell and a higher number of LDs, while the size of LDs remained comparable to that of wild-type cells (Fig. 2b). These findings indicate enhanced lipid storage and sustained Pah1 activity, suggesting that separase redirects lipid metabolism from storage pathways to membrane synthesis.

Next, to determine whether separase modulates nuclear envelope elongation during mitosis, we examined Sec63-GFP using time-lapse confocal microscopy in synchronised cultures during the metaphase-to-anaphase transition by Cdc20 depletion. During metaphase arrest, cells continue phospholipid biogenesis, leading to distorted nuclear morphology and an increased nuclear surface area (Witkin et al., 2012) without affecting ER/NE elongation during anaphase. While wild-type cells underwent characteristic anaphase-associated membrane elongation (Fig. 2c), generating a bilobed nucleus connected by a narrow bridge, *esp1-2* cells failed to efficiently elongate the NE during anaphase. These results suggest that separase is required for nuclear membrane elongation during this stage.

Remarkably, deletion of *PAH1* restored membrane elongation in the *esp1-2* background. Although *esp1-2 pah1Δ* cells displayed substantial membrane abnormalities characteristic of Pah1 deficiency, NE was able to extend along the mother-bud axis during anaphase, correlating with the improved growth of the double mutant (Fig. 2c).

Analysis of the nucleoplasmic marker Pus1-mCherry further revealed that separase deficiency compromised anaphase membrane elongation and proper nuclear partitioning. In *esp1-2* cells, bilobed nuclei were formed but remained near the bud neck and failed to migrate efficiently toward the opposite cell poles (Fig. 2d). The nuclear membrane predominantly exhibited a spherical shape, which further supports the continued activity of Pah1 in the *esp1-2* mutant.

Moreover, loss of Pah1 partially restored nuclear movement, although severe nucleoplasmic signal fragmentation following NE/ER aberrant expansions was frequently observed (Fig. 2d-e). These findings suggest that defects in nucleoplasmic integrity are exacerbated by *esp1-2* inactivation in cells with compromised Pah1 activity. Therefore, we conclude that separase plays a crucial role in regulating nuclear morphology and integrity, affecting both the membrane structure and nuclear content.

To determine whether separase promotes NE elongation, we ectopically expressed separase (*GAL1*-*ESP1*) in metaphase-arrested cells by depleting Cdc20. Spc42-eYFP was used as an SPB marker to monitor the progression of anaphase. Control cells without separase overexpression displayed only limited NE expansion, a characteristic of prolonged metaphase arrest (Fig. 3a). In contrast, separase induction was sufficient to trigger pronounced NE elongation and SPB separation, demonstrating that separase actively promotes anaphase NE elongation during mitosis.

**Figure 3.**
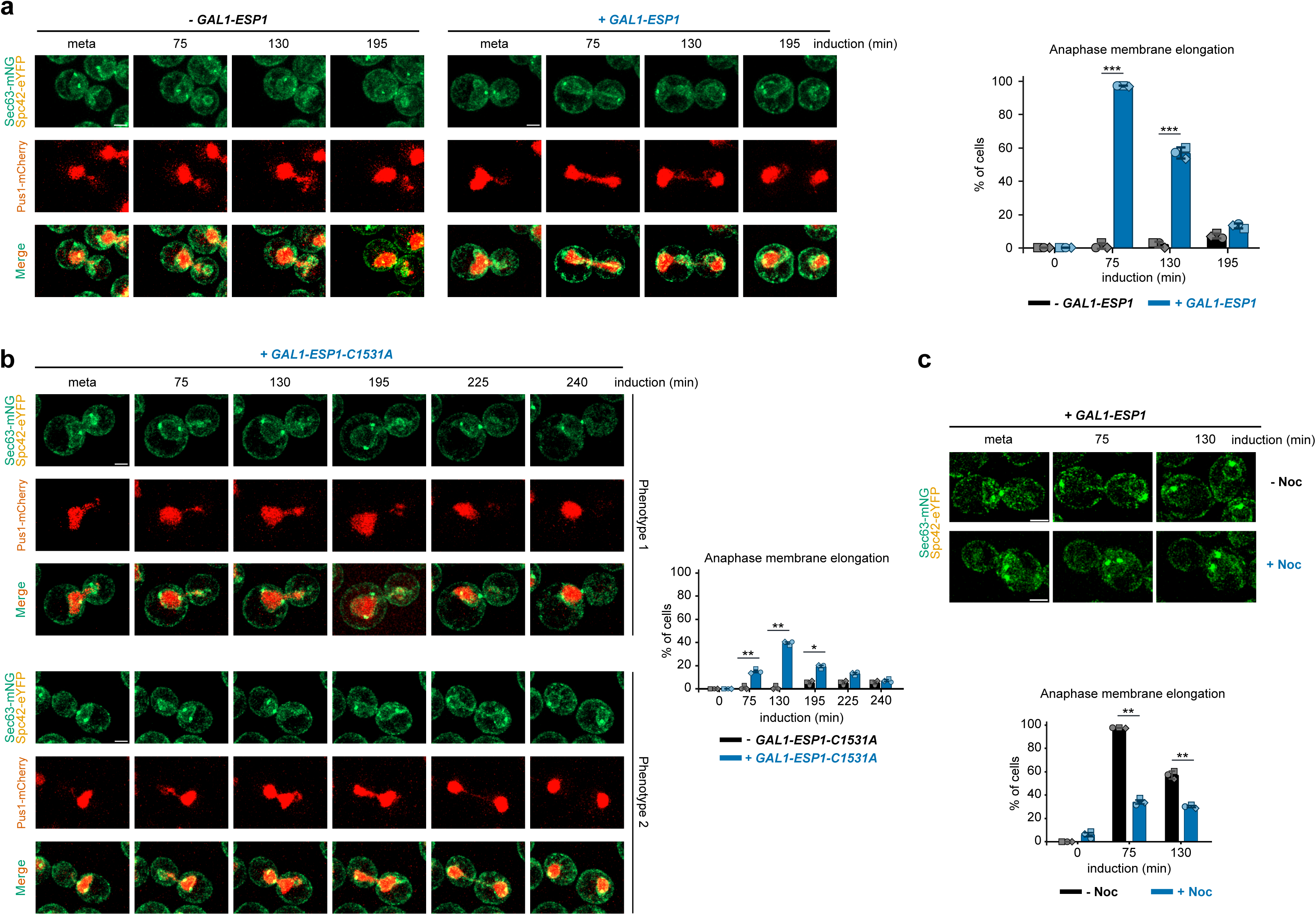
Separase promotes nuclear envelope elongation during mitosis. (**a**) Ectopic expression of separase promotes nuclear membrane elongation. Cells from strain *GAL1-ESP1* (Y2536) expressing *SEC63-*mNG (NE/ER), *SPC42*-eYFP (spindle pole body) and *PUS1-*mCherry (nucleoplasm) were arrested in metaphase for 3 h through Cdc20 depletion, followed by the induction of separase via the addition of galactose. An aliquot of the culture without galactose was used as a control. The cells were analysed by in vivo confocal fluorescence microscopy using an Airyscan 2 detector, with images captured at 5 minutes intervals. Images are representative of at least three independent experiments. Scale bar, 2 μm. The percentage of cells with anaphase membrane elongation was determined at the indicated times after separase induction. Each symbol represents one independent biological replicate (n = 3; 35, 35, and 30 cells analysed per replicate), and bars indicate the mean ± SEM. Comparisons between − *GAL1-ESP1* and + *GAL1-ESP1* at each time point were performed using paired t tests with Holm’s correction; the overall effects of condition, time, and their interaction were assessed by two-way repeated-measures ANOVA (time × condition interaction, p<0.0001). (**b**) Induction of anaphase nuclear elongation requires the catalytic activity of separase. Strain *GAL1-ESP1-C1531A* (Y2516), which expresses *SEC63-*mNG (NE/ER), *SPC42*-eYFP (spindle pole body) and *PUS1-*mCherry (nucleoplasm), was arrested in metaphase for three hours through Cdc20 depletion. Subsequently, *ESP1-C1531A* was induced by the addition of galactose. An aliquot of the culture without galactose served as a control. The cells were analysed using in vivo confocal fluorescence microscopy with an Airyscan 2 detector, and images were captured at five-minute intervals. Images are representative of at least three independent experiments. Scale bar, 2 μm. Statistical comparisons were performed as in a (time × condition interaction, p<0.0001). (**c**) Mitotic spindle assembly is required for separase-induced anaphase nuclear membrane elongation. Strain *GAL1-ESP1* (Y2503) expressing *SEC63-*mNG and *SPC42*-eYFP was arrested in metaphase for 3 h with nocodazole before the induction of separase via the addition of galactose. A strain (Y2519) without nocodozale and arrested in metaphase by Cdc20 depletion served as a control. Images are representative of at least three independent experiments. Scale bar, 2 μm. Quantification represents the percentage of cells with anaphase membrane elongation in untreated (−Noc) and nocodazole-treated (+Noc) cells. Differences between +Noc and −Noc at each time point were assessed by two-sided Welch’s t tests with Holm’s correction for multiple comparisons. Statistical significance: *p<0.05; **p<0.01; ***p<0.001. Source data are available for this figure: SourceData F3.

Next, we tested whether this function depends on separase proteolytic activity. Expression of the catalytically inactive mutant, *esp1-C1531A,* at levels comparable to those of WT Esp1 failed to efficiently induce membrane elongation. Approximately half of the cells displayed no elongation (phenotype 1), while the remaining cells showed a marked delay (phenotype 2) compared to cells overexpressing wild-type separase (Fig. 3b). These results demonstrate that the proteolytic activity of separase is required for efficient anaphase NE elongation.

As microtubule-dependent pulling forces during anaphase could potentially contribute to NE elongation, we analysed whether this process depends on spindle dynamics. Cells were arrested in metaphase by Cdc20 depletion and treated with nocodazole to prevent microtubule polymerisation before separase induction. Inhibition of microtubule polymerisation abolished separase-induced NE elongation despite separase overexpression (Fig. 3c), indicating that this process requires spindle-dependent anaphase forces.

Together, these results identify separase as a key regulator of NE elongation during mitosis. Separase is both necessary and sufficient to promote efficient membrane elongation, thereby supporting membrane growth required for faithful chromosome segregation during anaphase. Notably, the phenotypes observed upon expression of catalytically inactive separase suggest that separase promotes NE elongation through modulation of Pah1 function while simultaneously engaging at least one additional pathway that depends on its proteolytic activity.

### Separase controls Pah1 through mitotic phosphorylation

To explore how separase regulates Pah1 activity, we first investigated whether separase and Pah1 physically interacted. Co-immunoprecipitation experiments failed to detect a stable association. Although we cannot exclude the possibility of a weak or transient interaction that eludes detection, these results suggest that separase regulates Pah1 indirectly. This regulation might occur through intermediary proteins controlled by separase, such as Cdc28, PP2A, or Cdc14.

Phosphorylation is a crucial mechanism for regulating both Pah1 membrane localisation and its activity in lipid biosynthesis. To investigate whether separase influences Pah1 phosphorylation levels during mitosis, we analysed its phosphorylation dynamics in wild-type and *esp1-2* mutant strains. Cells were synchronised in metaphase by Cdc20 depletion and then released into anaphase while maintaining separase inactivation. In wild-type cells, slower-migrating phosphorylated Pah1 isoforms accumulated during metaphase and early anaphase (t=0–25 min) and disappeared later in mitosis (Fig. 4a). These findings suggest that Pah1 is phosphorylated during early mitosis, consistent with a previous study (Santos-Rosa et al., 2005). Interestingly, in the *esp1-2* mutant, a higher proportion of faster-migrating isoforms was observed during the metaphase-to-anaphase transition (t=0-25 min), indicating lower Pah1 phosphorylation than in wild-type cells. This suggests that separase contributes to the maintenance of Pah1 phosphorylation during early mitosis.

**Figure 4.**
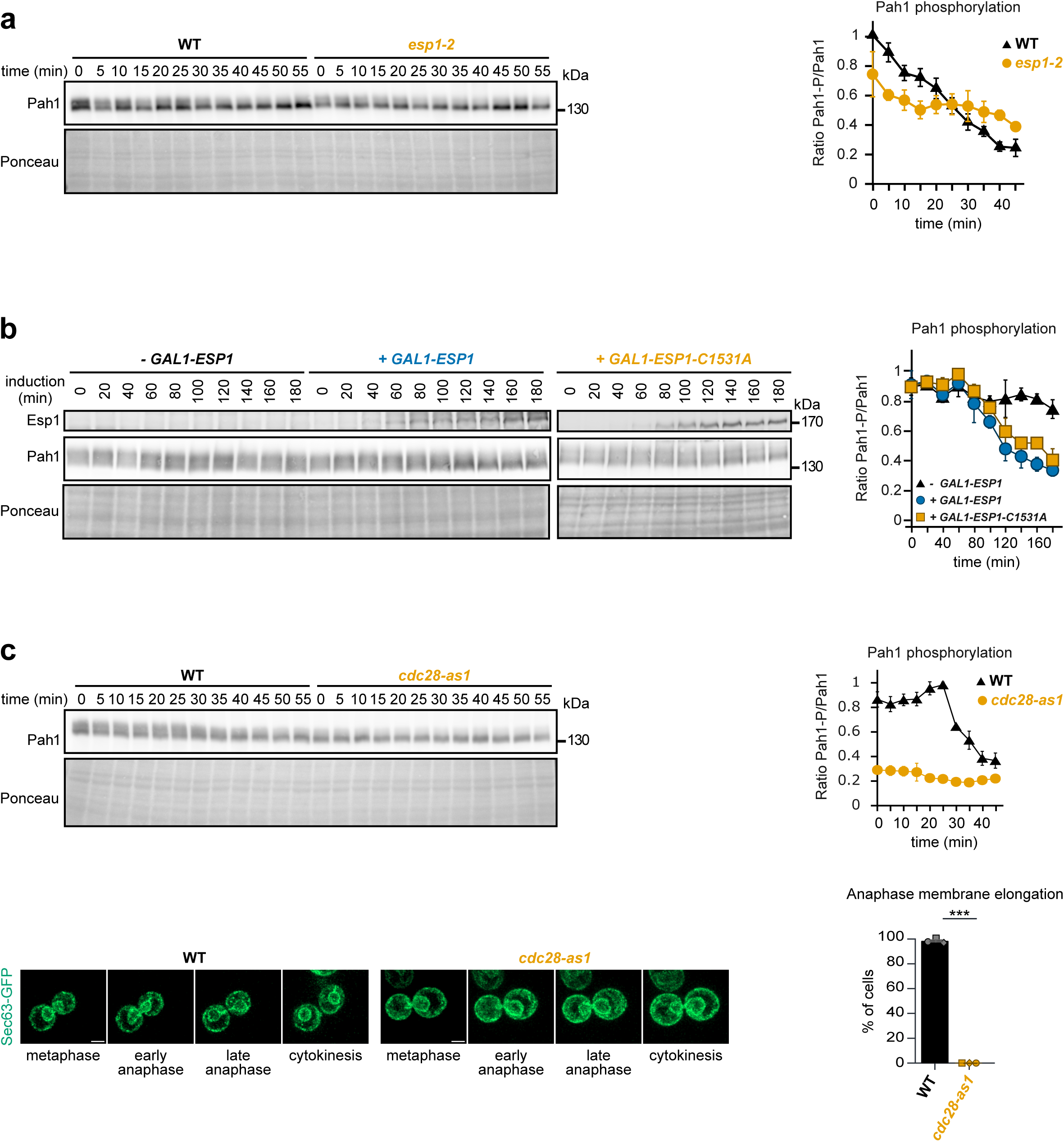
Separase and Cdk1 coordinate the phosphorylation of Pah1. (**a**) Inactivation of separase results in decreased phosphorylation of Pah1. Wild-type (Y2104) and *esp1-2* (Y2114) cells were arrested in metaphase through Cdc20 depletion for 3 hours at 25 °C. Subsequently, separase was inactivated for 3 hours at 33 °C. The cells were then synchronously released into anaphase at 33 °C, with samples collected at 5-min intervals. Pah1 was detected via western blotting using an α-HA antibody, with Ponceau S staining serving as a loading control. The phosphorylation of Pah1 was quantified by calculating the Pah1-P/Pah1 ratio, with values normalised to the highest value observed in the control strain. The graphs present the mean ± SEM from three biological replicates. (**b**) Overexpression of either active or catalytically inactive separase results in reduced phosphorylation of Pah1 at later time points. *esp1-2* cells harboring *GAL1-ESP1* (Y2508) or *GAL1-ESP1-C1531A* (Y2515) were arrested in metaphase through Cdc20 depletion for 3 hours, followed by separase inactivation for an additional 3 hours. Samples were collected at 20-minute intervals over a 3-hour period. A culture without galactose addition was used as a control. Esp1 was detected using an α-FLAG antibody, while Pah1 detection was performed via western blotting with an α-HA antibody, and Ponceau S staining was employed as a loading control. The phosphorylation level of Pah1 was quantified by calculating the Pah1-P/Pah1 ratio, with values normalised to the highest value observed in the control strain. The graphs display the mean ± SEM from three biological replicates. (**c**) The *cdc28-as1* mutant prevents nuclear membrane elongation and decreases Pah1 phosphorylation. (upper panel) WT (Y2104) and *cdc28-as1* (Y2170) cells expressing HA-tagged endogenous Pah1 were arrested in metaphase by Cdc20 depletion and the Cdc28 inhibitor 1-NM-PP1 (1 μM) was added to each culture before synchronously released into anaphase. Samples were collected at 5 intervals. Pah1 was detected via western blotting using an α-HA antibody, with Ponceau S staining serving as a loading control. The phosphorylation of Pah1 was quantified by calculating the Pah1-P/Pah1 ratio, with values normalised to the highest value observed in the control strain. The graphs present the mean ± SEM from three biological replicates. (Bottom panel) Nuclear morphology was analysed in WT (Y2573) and *cdc28-as1* (Y2343) strains, in which *SEC63* was tagged with GFP, by in vivo confocal fluorescence microscopy using an Airyscan 2 detector, with images acquired every 2 min. Images are representative of at least three independent experiments. Scale bar, 2 μm. The percentage of cells with anaphase membrane elongation is shown. Each symbol represents one independent biological replicate (n = 3; 35, 35 and 30 cells analysed per replicate) and bars indicate the mean ± SEM. Differences were assessed by a two-sided Welch’s t-test. Statistical significance: ***p<0.001. Source data are available for this figure: SourceData F4.

Analysis of cells ectopically expressing *ESP1* showed that Pah1 dephosphorylation occurred exclusively at later time points (Fig. 4b). Separase induction cleaves the cohesin subunit Scc1, promotes mitotic spindle elongation, and triggers Cdc14 activation (Queralt et al., 2006; Sullivan & Uhlmann, 2003). Therefore, separase may promote Pah1 dephosphorylation during anaphase by facilitating the release and activation of Cdc14.

Previous studies have identified Cdk1 (Cdc28 in budding yeast) as a Pah1 kinase (Choi et al., 2011; Santos-Rosa et al., 2005). Since Cdc28-Clb2 is the main mitotic kinase, we wondered whether this kinase is responsible for the phosphorylation of Pah1 during the metaphase-to-anaphase transition. Cells carrying the ATP analogue-sensitive Cdk1 allele *cdc28-as1* (Bishop et al., 2000) were arrested in metaphase by Cdc20 depletion, then *cdc28-as1* was inhibited with 1 NM-PP1, and Cdc20 was re-induced to synchronously release cells into anaphase. Inhibition of *cdc28-as1* abolished the accumulation of phosphorylated Pah1 isoforms during mitosis (Fig. 4c), confirming that Pah1 phosphorylation in mitosis depends on Cdk1 activity. Furthermore, membrane elongation was severely impaired in *cdc28-as1* cells. In certain instances, the reorganisation of the nuclear membrane was noted, resulting in its retention within one of the daughter cells. Furthermore, the aberrant membrane expansions commonly linked to metaphase arrest were absent. Instead, the nuclear membrane exhibited an undistorted, more spherical morphology relative to wild-type cells, which aligns with a dephosphorylated, active state of Pah1. These observations suggest that Cdk1-dependent phosphorylation of Pah1 plays a role in mitotic membrane elongation.

Next, we investigated whether the residues mutated in *PAH1-7A* corresponded to the critical sites phosphorylated during mitosis. To address this question, wild-type and *PAH1-7A* cells were arrested in G1 using α-factor and released into a synchronous cell cycle. Analysis of Pah1 electrophoretic mobility revealed the accumulation of slower-migrating phosphorylated isoforms as the wild-type cells entered mitosis (Fig. S4). In contrast, these slower-migrating forms were absent in *PAH1-7A* mutant cells, indicating that the residues mutated in *PAH1-7A* include the major sites responsible for Pah1 phosphorylation during mitosis.

Separase promotes Cdc14 activation at anaphase onset by downregulating PP2A-Cdc55 phosphatase (Játiva et al., 2019; Queralt et al., 2006). Based on this, we hypothesised that separase may regulate Pah1 phosphorylation via PP2A-Cdc55 inactivation and/or Cdc14 activation. If PP2A-Cdc55 counteracts Cdk1-mediated phosphorylation of Pah1, loss of Cdc55 is expected to result in hyperphosphorylation of Pah1. However, the absence of Cdc55 did not significantly alter Pah1 phosphorylation, suggesting that this phosphatase is not the principal regulator of Pah1 phosphorylation (Fig. S5a). Strikingly, *cdc55Δ* cells exhibited aberrant nuclear membrane expansions, reminiscent of phenotypes observed in the loss-of-function Pah1 mutants (Fig. S5b). This suggests that PP2A-Cdc55 phosphatase plays an additional role in nuclear morphology dynamics, independent of Pah1 phosphorylation.

To investigate the influence of Cdc14 activity on Pah1 phosphorylation during mitosis, we assessed Pah1 phosphorylation in cells carrying the temperature-sensitive cdc14-3 mutant allele. In *cdc14-3* mutant cells, hyperphosphorylated forms of Pah1 remained present throughout anaphase (Fig. 5a). This observation corresponds with the continued membrane elongation seen in late anaphase in cells arrested due to *cdc14-3* inactivation, which results in membrane curvature around the cell, indicating ongoing Pah1 inactivation. These results indicate that Cdc14 strongly influences Pah1 phosphorylation and activity.

**Figure 5.**
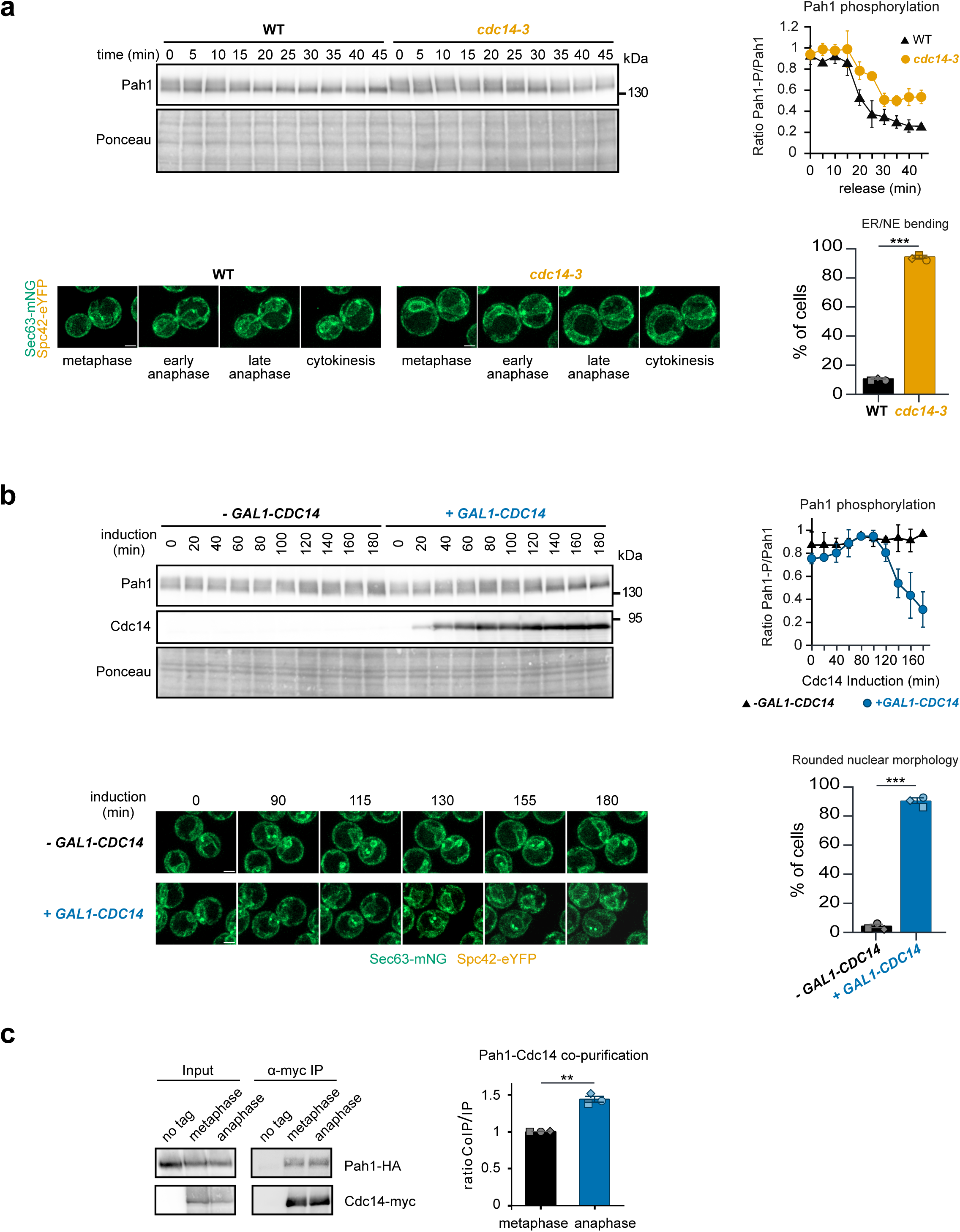
Cdc14 interacts with Pah1 and promotes its dephosphorylation at mitotic exit. (**a**) Cdc14 is required for the dephosphorylation and activation of Pah1 during mitotic exit. (Upper panel) Wild-type (Y2104) and *cdc14-3* (Y2169) cells, which endogenously express *PAH1* with an HA tag, were arrested in metaphase for 3 hours at 25 °C. Subsequently, the cells were incubated at 37 °C for 1 hour to inactivate Cdc14 and synchronously released into anaphase. Samples were collected at 5-minute intervals. Pah1 was detected via western blotting using an α-HA antibody, with Ponceau S staining serving as a loading control. The phosphorylation of Pah1 was quantified as the Pah1-P/Pah1 ratio, with values normalised to the maximum value observed in the WT strain. The graphs represent the mean ± SEM from three biological replicates. (Bottom panel) Nuclear morphology was examined in WT (Y2577) and *cdc14-3* (Y2555) strains, where *SEC63* was tagged with mNG and *SPC42* with eYFP, using in vivo confocal fluorescence microscopy equipped with an Airyscan 2 detector. Images were captured at 2-minute intervals. Two representative cells, arrested in late anaphase due to *cdc14-3* inactivation, are presented. The proportion of cells exhibiting ER/NE bending was quantified across three independent biological replicates. Differences were assessed using a two-sided Welch’s t-test. Statistical significance: **p<0.01. (**b**) Overexpression of *CDC14* results in decreased phosphorylation of Pah1 and disrupts the elongation of the nuclear membrane during anaphase. (Upper panel) *GAL1-CDC14* cells (Y2520) were subjected to metaphase arrest through Cdc20 depletion for 3 hours. Subsequently, galactose was introduced to half of the culture (+*GAL1-CDC14*), while the other half remained without galactose, serving as a non-induced control (−*GAL1-CDC14*). Samples were collected at 20-minute intervals over a 3-hour period. Detection of Cdc14 was performed using an α-MYC antibody, and Pah1 was identified with an α-HA antibody through western blotting. Ponceau S staining was employed as a loading control. The phosphorylation level of Pah1 was assessed by determining the Pah1-P/Pah1 ratio, with values normalised to the maximum value observed in the control lacking galactose. The graphs display the mean ± SEM derived from three biological replicates. (Bottom panel) *GAL1-CDC14* (Y2556) cells, expressing *SEC63* endogenously tagged with mNG and *SPC42* tagged with eYFP, were arrested in metaphase by Cdc20 depletion and galactose was introduced to half of the culture to induce ectopic Cdc14 expression (+*GAL1-CDC14*). Samples were analysed via in vivo confocal fluorescence microscopy employing an Airyscan 2 detector, with image acquisition occurring every 5 minutes. The images presented are representative of three independent experiments. Scale bar represents 2 μm. The proportion of cells exhibiting a rounded nuclear morphology was quantified across three independent biological replicates. Statistical differences were evaluated using a two-sided Welch’s t-test. Statistical significance: ***p<0.001. (**c**) Cdc14 is physically associated with Pah1. The strain *PAH1-3HA CDC14-18MYC* (Y2602) was arrested in metaphase via Cdc20 depletion and subsequently released synchronously into anaphase. Samples were collected at both metaphase and 20–30 min post-release (anaphase). Cdc14 was purified from protein extracts, and the co-immunopurification of Pah1 was evaluated via western blotting. A strain lacking tagged Cdc14 (Y2535) served as a negative control (no tag). The blots presented are representative of three independent experiments. The co-immunoprecipitation signal during anaphase was quantified relative to the corresponding metaphase sample of each biological replicate. Mean fold change 1.44 (95% CI 1.28-1.61), paired two-tailed t test on log2-transformed values. Statistical significance: **p<0.01. Source data are available for this figure: SourceData F5.

Furthermore, in metaphase-arrested cells, Cdc14 overexpression shifted the population toward faster-migrating Pah1 isoforms, indicating Pah1 dephosphorylation (Fig. 5b). Without Cdc14 overexpression, cells showed nuclear membrane expansion due to cell cycle arrest, whereas SPBs remained unseparated. In contrast, ectopic expression of Cdc14 inhibited nuclear membrane elongation, resulting in a more rounded nuclear morphology, which is indicative of Pah1 activation. As previously reported, Cdc14 overexpression resulted in progression through cytokinesis without proper partitioning of the nucleus and SPBs. Interestingly, Pah1 co-purified with Cdc14 during mitosis (Fig. 5c), with a slight increase in anaphase when Cdc14 was activated, suggesting a direct regulatory interaction between Cdc14 and Pah1. These findings highlight the role of Cdc14 as a key phosphatase in regulating Pah1 phosphorylation during mitosis.

Our findings support a model in which separase coordinates chromosome segregation and membrane biogenesis during mitosis in yeast. Pah1 occupies a strategic position in lipid metabolism by determining whether PA is channelled toward PL synthesis or TAG production. Our results suggest that separase promotes a transient phase of Pah1 inhibition during early mitosis via Cdk1-dependent phosphorylation. This inhibition allows PA accumulation, stimulating PL biosynthesis and membrane elongation during anaphase. Subsequently, Cdc14-dependent dephosphorylation reactivates Pah1, restoring lipid flux toward DAG and TAG synthesis, and preventing excessive membrane proliferation (Fig. 6a). Therefore, separase appears to regulate membrane biogenesis indirectly through its established role in promoting Cdc14 activation (Queralt et al., 2006; Sullivan & Uhlmann, 2003) and shifting the balance between Cdk1 and Cdc14 activities at anaphase onset (Bouchoux & Uhlmann, 2011).

**Figure 6.**
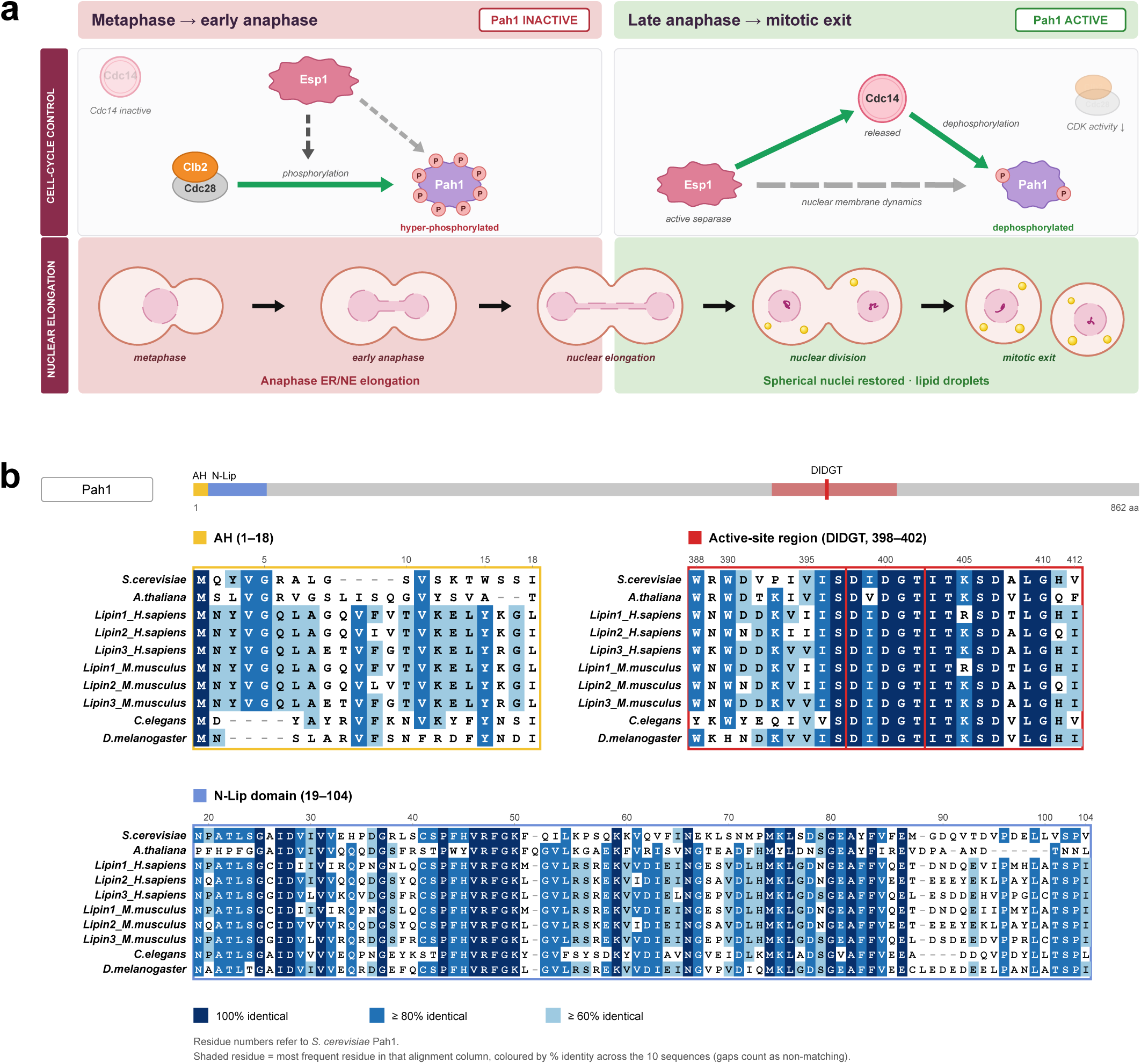
Model for the coordination of nuclear envelope dynamics and Pah1 regulation by separase. (**a**) Proposed model. During metaphase, Clb2-Cdc28 maintains Pah1 in a hyperphosphorylated state, whereas inactive separase (Esp1) inhibits the elongation of the nuclear membrane. At the onset of anaphase, separase activation results in Pah1 inactivation, facilitating rapid elongation of the nuclear membrane, which is necessary for chromosome segregation. During anaphase, active separase induces the release of Cdc14, and the concurrent decline in Cdk1 activity leads to Pah1 dephosphorylation and activation. This process is associated with nuclear division, restoration of spherical nuclei, and lipid droplet formation during mitotic exit. (**b**) Representation of the conserved Pah1 domains. Schematic representation of *S. cerevisiae* Pah1 (862 aa) and enlarged views of the corresponding regions from the multiple sequence alignment of Pah1 with orthologues from *A. thaliana*, *H. sapiens* (Lipin1–3), *M. musculus* (Lipin1–3), *C. elegans,* and *D. melanogaster* (aligned with UniProt). Conservation of the Pah1 N-terminal amphipathic helix (AH, residues 1–18), N-Lip domain (19–104), and catalytic DIDGT motif (398–402) is shown. The residue numbers refer to *S. cerevisiae* Pah1 and are shaded according to the percentage of identity across the sequences shown (100%, ≥80%, and ≥60% identical). (**c**) Residue E183 is conserved. Alignment of *S. cerevisiae* Pah1 with human and mouse Lipin1–3. E183 is boxed, and the asterisks indicate 100% identical residues. Residues are shaded according to the percentage of identity across the sequences shown (100%, ≥80%, and ≥60% identical).

## Discussion

### Separase coordinates chromosome segregation with nuclear envelope biogenesis

Mitotic progression requires the precise coordination of chromosome segregation and large-scale remodelling of cellular architecture. Although separase is best known for triggering anaphase onset through cohesin cleavage, accumulating evidence indicates that its functions extend beyond chromosome segregation to coordinate multiple cellular processes during mitosis. Our research identifies NE remodelling as an additional separase-regulated process. In this study, we demonstrated that separase activity is required for proper NE elongation during anaphase and revealed an unexpected functional link between separase and the lipid metabolic machinery controlling membrane biogenesis.

Several observations support this conclusion. First, the loss of separase function causes a severe defect in NE elongation during mitosis. Second, ectopic separase expression is sufficient to induce extensive NE elongation in metaphase-arrested cells. Third, genetic suppression analyses identify loss-of-function mutations in the lipin phosphatidate phosphatase Pah1 as a suppressor of the temperature-sensitive *esp1-2* mutant. Together, these findings support a model in which separase not only drives mechanical events of chromosome segregation but also promotes membrane growth required to accommodate nuclear division.

This regulatory logic may be particularly important in organisms undergoing closed mitosis, in which the nuclear envelope remains intact throughout cell division. Under these conditions, chromosome segregation requires coordinated expansion and nuclear partitioning. Our results therefore place separase at a central position linking chromosome segregation to nuclear morphogenesis. More broadly, because nuclear envelope remodelling at mitotic exit also requires coordinated membrane biogenesis in organisms undergoing open mitosis, our findings raise the possibility that coupling lipid metabolism to chromosome segregation represents a conserved principle of nuclear remodelling across eukaryotes.

### Separase is a key modulator of Nuclear Membrane Dynamics and lipid metabolism

Our data identified the lipin orthologue Pah1 as a major downstream component of the separase-dependent membrane remodelling pathway. Multiple independent loss-of-function *pah1* alleles partially suppressed the growth defects of *esp1-2*, whereas increased Pah1 activity exacerbated separase deficiency. Nevertheless, the suppressor mutants died at 37 °C, most likely due to unresolved chromosome segregation defects. Consistently, Pah1 loss-of-function mutations did not rescue the growth of separase-null mutants using a separase auxin degron (*esp1-aid*) (data not shown).

Moreover, separase inactivation results in increased lipid droplet (LD) accumulation and reduced Pah1 phosphorylation, both of which are consistent with increased Pah1 activity. This phenotype aligns with increased Pah1 activity and mirrors conditions characterised by hyperactive Pah1 (*PAH1-7A*), suggesting that separase suppresses Pah1 activity to facilitate phospholipid synthesis and nuclear envelope (NE) elongation. Notably, LD accumulation in *esp1-2* mutants persisted even when Pah1 function was impaired (*esp1-2 pah1Δ* data not shown), indicating that separase also affects LD biogenesis through a Pah1-independent pathway. Collectively, these findings suggest that separase regulates TAG/LD homeostasis through both Pah1-dependent lipid partitioning and a Pah1-independent LD biogenesis pathway.

Our study reveals a sophisticated regulatory network in which Cdc14 phosphatase and Cdk1 kinase antagonistically control Pah1 activity to govern nuclear envelope (NE) dynamics during mitosis. In *cdc28-as1* mutants, reduced Pah1 phosphorylation promotes TAG synthesis, yielding spherical nuclei and suppressing NE deformations, even in metaphase-arrested cells. This contrasts with *esp1-2*, where residual Cdk1 activity maintains partial Pah1 inhibition, permitting limited phospholipid production. Cdk1’s dual function, directly phosphorylating Pah1 and activating separase, might explain why *cdc28-as1* fully rescues NE sphericity, whereas *esp1-2* does not. These observations place Pah1 downstream of the separase-Cdc14 signalling axis that orchestrates mitotic progression. While previous work established that separase promotes Cdc14 activation at anaphase onset (Queralt et al., 2006; Sullivan & Uhlmann, 2003) and antagonises Cdk1 activity through Cdc14-dependent dephosphorylation events (Bouchoux & Uhlmann, 2011), the relevance of this pathway for membrane biogenesis was not understood. Our results suggest that Pah1 is a key target through which this regulatory module controls lipid metabolism and nuclear envelope elongation. Thus, the regulation of Pah1 phosphorylation by Cdc14 provides a mechanistic framework linking separase activation to the membrane remodelling events that accompany chromosome segregation and mitotic exit.

### Pah1 inhibition is necessary but not sufficient to explain separase-dependent nuclear envelope elongation

Although our genetic and biochemical data strongly support a role for Pah1 in the separase pathway, several observations indicate that Pah1 regulation alone cannot fully explain separase-dependent NE elongation. Notably, the induction of catalytically inactive separase failed to efficiently promote membrane elongation despite preserving the phosphorylation status of Pah1. In addition, ectopic expression of separase in the *PAH1-7A* non-phosphorylatable mutant was still able to induce membrane elongation during anaphase, indicating that the major mitotic phosphorylation sites of Pah1 are not sufficient to account for all separase-dependent membrane remodelling events.

These findings suggest that separase regulates NE elongation through at least two partially independent mechanisms. One branch controls lipid homeostasis by modulating Pah1 phosphorylation, generating the phospholipid synthesis program required for membrane elongation. The second branch appears to depend on separase proteolytic activity and may act downstream or in parallel to coordinate NE remodelling with spindle elongation and chromosome segregation.

This interpretation is further supported by the observation that microtubule depolymerisation abolishes separase-induced membrane elongation. Therefore, membrane growth alone is unlikely to be sufficient for productive anaphase nuclear elongation. Instead, PL synthesis and spindle-generated mechanical forces likely cooperate to drive the characteristic bilobed nuclear morphology observed during anaphase.

### Evolutionary Conservation of Pah1/Lipins in Nuclear Morphogenesis

Lipins constitute an evolutionarily conserved family of phosphatidate phosphatases that regulate lipid metabolism from yeast to mammals (Csaki & Reue, 2010). Structural analysis revealed a high conservation of functional domains, including the N-terminal amphipathic helix, N-LIP domain, and catalytic centre, highlighting their critical roles in lipid metabolism (Fig. 6b).

The conservation of the Pah1 structure and regulatory phosphorylation mechanisms suggests that the principles uncovered here may extend beyond budding yeast. Mammalian lipin-1 is regulated by phosphorylation, particularly at Cdk1 consensus sites during mitosis, and by the CTDNEP1-NEP1R1 complex (orthologues of Nem1-Spo7), and participates in balancing membrane biogenesis and lipid storage (Gao et al., 2024), functions analogous to those performed by Pah1. Future studies should address whether the regulation of separase-mediated Pah1/lipin is conserved in other eukaryotes.

Interestingly, increasing evidence points to the previously unrecognised roles of separase in nuclear envelope biology in metazoans. Recent studies have reported interactions between separase and lamin proteins in both *Drosophila* (Cipressa et al., 2025) and human cells (Picotto et al., 2024), suggesting a conserved relationship between separase and nuclear architecture. Notably, lamin B1 depletion leads to the enrichment of human separase on chromosomes, resulting in precocious sister chromatid separation and the formation of supernumerary centrosomes. In addition, Sepin-1, a separase inhibitor, reduces lamin B1 expression (Zhang & Pati, 2018). Together, these observations suggest that the separase-dependent regulation of nuclear envelope dynamics is conserved in metazoans.

Lipin proteins, Cdk1-dependent regulation, and nuclear envelope remodelling are highly conserved across eukaryotes, raising the possibility that similar mechanisms operate in metazoan cells. Future studies should determine whether mammalian separase also influences lipin activity and membrane dynamics during mitosis.

## Material and Methods

### Yeast strains, plasmids and growth conditions

All *Saccharomyces cerevisiae* strains used in this study were derived from the W303 genetic background; the complete genotypes are listed in Table S1. The plasmids used in this study are listed in Table S2. The *pah1-E183K* allele was subcloned from YCplac33-*pah1-E183K* into YCplac111 using *Kpn*I and *Sph*I restriction sites. HA-tagged *PAH1* alleles (YCplac111-*PAH1*-3HA, YCplac111-*PAH1-7A*-3HA, YCplac111-*pah1-E183K*-3HA, YCplac111-*pah1-AH3A-3HA,* and YCplac111-*pah1-2A*-3HA) were synthesised de novo using the VectorBuilder platform. All plasmids were propagated in chemically competent *Escherichia coli* (*E. coli*) DH5α cells (Thermo Fisher). Transformants were selected on LB (Luria–Bertani) medium containing 0.5% yeast extract, 1% tryptone, and 1% NaCl, supplemented with 50 μg/mL ampicillin. *E. coli* cultures were grown at 37 °C.

Yeast cells were grown at 25 °C, unless otherwise indicated, in rich YP medium (1% yeast extract, 2% peptone) supplemented with 2% glucose (YPD), 2% raffinose (YPRaf), 2% galactose plus 2% raffinose (YPGal/Raf), or in synthetic minimal medium (0.67% yeast nitrogen base supplemented with 40 μg/mL of the appropriate amino acids and nucleotides for auxotrophic selection) containing 2% of the indicated carbon source. Strains carrying a geneticin-resistance cassette were selected on YPD plates containing 200 mg/L G-418 (Formedium). Cultures were grown to the mid-exponential phase (OD₆₀₀ = 0.4-0.8), monitored using a Cell Density Meter Model 40 (Fisher Scientific), and verified by phase-contrast microscopy, with 60-70% of cells displaying a budded morphology.

Gene deletions and epitope tagging at endogenous loci were generated by homologous recombination using PCR-amplified cassettes (Knop et al., 1999; Wach, 1996). Strains expressing *CDC20* under the control of the galactose-inducible *GAL1* promoter or the methionine-repressible *MET3* promoter were generated by integrating the corresponding linearised plasmids, which were digested within the *CDC20* coding sequence with *MscI* (New England Biolabs). All yeast transformations were performed using the lithium acetate/PEG high-efficiency protocol (Gietz & Schiestl, 2007).

For tetrad analysis, haploid strains of opposite mating types were mated on YPD plates for 24 h at 25 °C, and diploids were selected on the appropriate selective media. Sporulation was induced by transferring diploid cells to sporulation medium (90 mM sodium acetate, 20 mM NaCl, 25 mM KCl, and 2 mM MgSO₄) for 3-4 days at 25 °C. Ascus walls were digested with 0.1% zymolyase 20T in 1 M sorbitol for 3 min at 30 °C, and tetrads were dissected on non-selective yeast peptone dextrose (YPD) plates using an MSM 300 dissection microscope (Singer Instruments). Spore genotypes were determined by replica plating onto the appropriate selective medium.

### Cell cycle synchronisation and inactivation of temperature-sensitive alleles

G1 arrest and mitotic synchronisation were performed as previously described (Monje-Casas et al., 2007; Moyano-Rodríguez et al., 2022). For G1 arrest, exponentially growing *MATa* cells were treated with 1 μg/mL α-factor for 45 min, followed by up to two additional doses of 0.5 μg/mL at 45-min intervals, until more than 90% of the cells were unbudded. Cells were released from arrest by filtration, washing, and resuspension in fresh medium lacking pheromones.

For metaphase arrest in *GAL1-CDC20* strains, cells were grown to the exponential phase in galactose-containing medium, filtered, washed, and resuspended in YPRaf for 3–4 h. Metaphase arrest was verified by phase-contrast microscopy, in which more than 90% of cells displayed large buds. Cells were synchronously released into anaphase by the addition of galactose to a final concentration of 2%. In *MET3-CDC20* strains, cells were grown in minimal medium lacking methionine and subsequently shifted to medium containing 2 mM methionine for 3–4 h to deplete Cdc20. Cells were released by filtration and resuspension in methionine-free medium.

The temperature-sensitive *esp1-2* allele was inactivated by shifting exponentially growing cultures to 33 °C for 4 h. When inactivation was required in metaphase-arrested cells, cultures were first arrested in metaphase by Cdc20 depletion for 3 h at 25 °C, and then shifted to 33 °C for an additional 3 h before release into anaphase. The cultures were maintained at 33 °C throughout the experiment. The temperature-sensitive *cdc14-3* allele was inactivated by incubating metaphase-arrested cells for 1 h at 37 °C before release into anaphase, and this temperature was maintained throughout the experiment.

Ectopic overexpression of *ESP1*, the catalytically inactive separase mutant *esp1-C1531A*, and *CDC14* was achieved using the galactose-inducible *GAL1/10* promoter. Cells were grown to the exponential phase in raffinose-containing minimal medium lacking methionine, arrested in metaphase by the addition of methionine (2 mM final concentration) for 3-4 h, and induced by direct addition of galactose to a final concentration of 2%.

To inhibit the analogue-sensitive *cdc28-as1* allele (Bishop et al., 2000), metaphase-arrested cells were treated with 1 μM 1-NM-PP1 and released into anaphase by Cdc20 re-induction in the continued presence of the inhibitor. Where indicated, microtubules were depolymerised by treatment of metaphase-arrested cultures with nocodazole before separase induction.

### Serial dilution (spot) growth assays

Exponentially growing cultures were adjusted to equal cell density, and 10-fold serial dilutions were spotted onto YPD or selective minimal medium plates containing glucose or galactose, as indicated. Plates were incubated at 25 °C, 27 °C, or 37 °C for 2–3 days before imaging.

### Whole-cell protein extraction and immunoblotting

Whole-cell protein extracts were prepared using the trichloroacetic acid (TCA) method (Vaquero-Pelaz et al., 2026). Cells were harvested by centrifugation, resuspended in ice-cold 20% TCA, and incubated for at least 10 min on ice or overnight at 4 °C. Following washes with 1 M Tris base, the cell pellets were resuspended in 2 × SDS-PAGE loading buffer, mixed with an equal volume of glass beads (425–600 μm), and lysed mechanically using a Precellys 24 homogeniser (Bertin Technologies). Lysates were clarified by centrifugation and either analysed immediately or stored at -20 °C.

Protein extracts were resolved on 8% SDS-PAGE gels and transferred onto nitrocellulose membranes. The membranes were blocked in 2% non-fat milk in PBS-Tween (PBS, 0.02% Tween-20) and incubated with the primary antibody for 2 h at room temperature or overnight at 4 °C, followed by incubation with the appropriate HRP-conjugated secondary antibodies for 1 h. Signals were developed using enhanced chemiluminescence reagents: Supersignal Pico Plus, ECL West Pico (Thermo Fisher Scientific), or ECL Select (Cytiva), and imaged on an Amersham Imager LAS 4000 (Cytiva) or iBright Imaging System 1500 (Thermo Fisher Scientific). Band intensities were quantified using ImageJ/Fiji (RRID:SCR_003070) (Schindelin et al., 2012). Total protein was visualised by Ponceau S staining of the membranes and used as a loading control.

Pah1 phosphorylation was monitored in strains expressing Pah1 tagged at its endogenous locus with a 6HA epitope (*PAH1*-6HA) or expressed from centromeric plasmids as 3HA-tagged alleles (*PAH1*-3HA, *PAH1-7A*-3HA, *pah1-E183K*-3HA, *pah1-AH3A-3HA,* and *pah1-2A*-3HA). Pah1 phosphorylation was assessed by electrophoretic mobility-shift analysis on SDS-PAGE. Isoforms were detected by immunoblotting with an anti-HA antibody, and the relative abundance of phosphorylated and dephosphorylated Pah1 was quantified using ImageJ/Fiji (RRID:SCR_003070). Phosphorylation levels are expressed as the ratio of phosphorylated (slower-migrating) to total Pah1 (Pah1-P/Pah1), normalised as indicated in each figure legend.

### Co-immunoprecipitation of proteins

Co-immunoprecipitation assays were performed as previously described (Vaquero-Pelaz et al., 2026). Briefly, approximately 10⁸ cells from metaphase-arrested and anaphase cultures were harvested, washed with 1 × PBS, and lysed in lysis buffer (50 mM HEPES-KOH pH 7.5, 70 mM KOAc, 5 mM Mg(OAc)₂, 10% glycerol, 0.1% Triton X-100, 1 mM DTT) supplemented with protease and phosphatase inhibitors (8 μg/mL protease inhibitors (leupeptin, pepstatin, aprotinin), 1 mM PMSF, 1 tablet of complete protease inhibitor without EDTA (Roche), 5 mM β-glycerophosphate, and 4 μg/mL NaF phosphatase inhibitors, and 1 tablet of PhosStop (Roche)). Cell lysis was performed using glass beads in a Precellys 24 homogeniser (Bertin Technologies) for six cycles of 10 s at 5000 rpm. Clarified lysates were incubated with anti-Myc (Covance Cat# MMS-150P-1000, RRID:AB_291322) primary antibody for at least 1 h on ice, and immunocomplexes were captured using Protein G-conjugated Dynabeads (Life Technologies) for 1 h at 4 °C with rotation. Beads were washed sequentially with lysis buffer containing increasing concentrations of KOAc (100, 120, and 150 mM), followed by a final wash with 60 mM NaOAc. Bound proteins were eluted in 2 × SDS-PAGE loading buffer and analysed by immunoblotting.

Co-immunoprecipitated proteins were quantified using ImageJ/Fiji (RRID:SCR_003070) by densitometry, background-subtracted using the negative control, and normalised to the immunoprecipitated bait within each biological replicate. Because protein loading differed between independent replicates, introducing a replicate-specific multiplicative scaling factor, statistical analysis was performed on log2-transformed values using paired two-tailed t-tests (mathematically equivalent to a one-sample t-test on log2 anaphase/metaphase ratios).

Primary antibodies used for immunoblotting were α-HA clone F7 (Santa Cruz Biotechnology Cat# sc-7392 HRP, RRID: AB_2894930), α-myc clone 9E10 (Covance Cat# MMS-150P-1000, RRID:AB_291322), and α-FLAG (Merck Cat#F3165, RRID: AB_259529). Secondary antibodies were HRP-conjugated anti-mouse and anti-rabbit (Cytiva).

### Lipid droplet staining, imaging and quantification

Lipid droplets (LDs) were visualised using the lipophilic dye BODIPY 493/503 (Life Technologies). Cells were grown at 25 °C in minimal medium to either exponential or post-diauxic shift (PDS) phase (OD₆₀₀ = 2.5-6). Where indicated, the *esp1-2* allele was inactivated by shifting the cultures to 33 °C for 4 h before staining. Cells were harvested by centrifugation and incubated with 1.25 μg/mL BODIPY 493/503 for 10 min. Images were acquired using a ZEISS Axio Observer Z2 microscope equipped with a 63x oil-immersion objective and a high-sensitivity monochromatic sCMOS camera (ORCA-Flash4.0 V2, Hamamatsu).

LDs were identified and quantified based on the total LD area per cell (LD formation) using ImageJ/Fiji macros developed in the laboratory of Dr. Symeon Siniossoglou (Lysyganicz et al., 2025). LD number and individual LD size (LD size) were quantified using the AI-based image-analysis software Arivis Pro (Zeiss). At least three independent fields were analysed for each strain and biological replicate.

### Phosphatidic acid sensor imaging and quantification

Accumulation of phosphatidic acid (PA) at the inner nuclear membrane was assessed using the PA biosensor *NLS-OPI1-Q2-*mCherry (Romanauska & Köhler, 2018) in strains co-expressing the ER/nuclear envelope marker Sec63-mNeonGreen (Sec63-mNG). Cells were grown at 25 °C in minimal medium to mid-exponential phase, harvested by centrifugation, and immobilised on microscopy slides for imaging. Images were acquired using a ZEISS Axio Observer Z2 microscope equipped with a 63 × oil-immersion objective and a high-sensitivity monochromatic sCMOS camera (ORCA-Flash4.0 V2, Hamamatsu). Images were processed and deconvolved using ImageJ/Fiji macros developed in the laboratory of Dr. Symeon Siniossoglou (Lysyganicz, Toprakcioglu, et al., 2025)

Biosensor localisation was quantified from fluorescence intensity line scans drawn across the nucleus, identified by the Sec63 signal. Cells displaying a single fluorescence peak were classified as showing nucleoplasmic localisation, whereas cells displaying two fluorescence peaks corresponding to the nuclear envelope were classified as showing nuclear envelope localisation. At least 100 cells were scored for each strain.

### Live-cell confocal microscopy

For live-cell imaging of the Sec63, Pus1, and Spc42 fluorescent reporters, cells were immobilised on multi-well slides (Ibidi) coated with 2 mg/mL concanavalin A in 1 × PBS. Images were acquired using a ZEISS LSM 980 confocal microscope equipped with an Airyscan 2 detector operating in super-resolution mode controlled by Zen Blue software (RRID:SCR_013672) and a 63 × objective (Plan-Apochromat 63x/1.4 Oil DIC M27).

Overexpression experiments with the *GAL1/10* promoter were performed by adding galactose, whereas non-induced cultures maintained in the same medium lacking galactose served as controls. Cells treated with nocodazole (10 μg/mL) were incubated for 2 h before imaging, and the drug was maintained throughout the experiment.

Time-lapse images of synchronised cultures were acquired every 2 min, whereas asynchronous cultures and galactose induction experiments were imaged every 4-5 min. Image acquisition and analysis were performed using Zen Blue software (RRID:SCR_013672). At least 30 cells were scored for each strain and each biological replicate.

### Indirect immunofluorescence

Cells were fixed with 3.7% formaldehyde in phosphate buffer (pH 6.4) for 1 h at 25 °C or overnight at 4 °C, washed, and converted to spheroplasts by digestion with 0.1 mg/mL Zymolyase 100T in phosphate buffer (pH 7.4, 1.2 M sorbitol, 0.2% β-mercaptoethanol) for 40–60 min at 30 °C. Spheroplasts were mounted on poly-L-lysine-coated multi-well slides, blocked in PBS-BSA (1 × PBS, 1% BSA), and incubated sequentially with primary and secondary antibodies diluted in blocking solution.

Primary antibodies were α-tubulin YOL1/34 (Bio-Rad Cat# MCA78G, RRID: AB_325005) and α-Cdc14 (Santa Cruz Biotechnology Cat# sc-12045, RRID: AB_671801). Secondary antibodies were Cy3-conjugated anti-goat (Jackson ImmunoResearch Labs Cat# 705-166-147, RRID: AB_2340413) and FITC-conjugated anti-rat antibodies (Millipore Cat# AP189F, RRID: AB_11212459). DNA was counterstained using mounting medium containing DAPI (Vectashield). Images were acquired on a Leica DM6 B Thunder epifluorescence microscope with an LED 5 fluorescence lamp and a Plan-APO CS 63x N.A 1.3 objective controlled by LAS X (RRID:SCR_013673). At least 100 cells were scored at each time point. Spindle length and Cdc14 localisation were analysed using ImageJ/Fiji.

### Epifluorescence microscopy of nuclear envelope and nucleoplasmic morphology

Nuclear envelope/ER morphology and nucleoplasmic morphology were analysed using epifluorescence microscopy in asynchronous cell populations. *pah1Δ* cells expressing *SEC63*-mNG and *SPC42*-eYFP from their endogenous locus (Fig. 1e) or co-expressing *SEC63*-mNG/*SPC42*-eYFP and *PUS1*-RFP as a nucleoplasmic marker (Fig. 1f) were transformed with centromeric plasmids carrying wild-type *PAH1* or the indicated *PAH1* alleles. Cells were grown at 25 °C in synthetic minimal medium to mid-exponential phase (OD₆₀₀ = 0.4–0.8), harvested by centrifugation, and immobilised on microscopy slides for imaging. Images were acquired using a ZEISS Axio Observer Z2 microscope equipped with a 63 × oil-immersion objective and a high-sensitivity monochromatic sCMOS camera (ORCA-Flash4.0 V2, Hamamatsu). At least 100 cells were scored per strain and biological replicate, and the percentage of affected cells was calculated.

### Quantification of nuclear envelope and nucleoplasm morphology

Nuclear morphology in wild-type cells was defined as a round nucleus with a smooth nuclear envelope contour surrounding the nucleoplasm. During anaphase, wild-type cells transiently display symmetric, spindle-aligned elongation of the nuclear envelope and associated ER, which accompanies nuclear division into daughter cells and resolves into two round nuclei upon cytokinesis. This physiological remodelling was scored as anaphase membrane elongation (Figs. 3 and 4c) and was distinguished from aberrant NE/ER morphology by its symmetric, bipolar geometry, occurrence specifically during anaphase, and complete resolution at the end of the cell cycle. In contrast, cells were scored as exhibiting aberrant NE/ER morphology (Fig. 1e, 5a, S5b) when the nuclear envelope and associated ER lacked the smooth, round contour of a spherical nucleus and appeared irregular, lobed, or expanded around the cell periphery. Cells were scored as showing nucleoplasmic deformation (Fig. 1f) when the nucleoplasm (Pus1-RFP signal) and/or nuclear envelope exhibited invaginations, bends, or irregular protrusions instead of a spherical morphology.

### Flow cytometry

DNA content was analysed using flow cytometry to monitor cell cycle progression. Cells collected from synchronisation experiments were fixed in 70% ethanol, treated with 0.2 mg/mL RNase A in 50 mM sodium citrate buffer (pH 7.4) for 1 h at 50 °C, and subsequently treated with 1 mg/mL proteinase K for an additional 1 h at 50 °C. DNA was stained with 16 μg/mL propidium iodide in sodium citrate buffer, and samples were analysed using a MACSQuant Analyser 10 (Miltenyi Biotec) and FlowJo software (RRID:SCR_008520) (BD Biosciences).

### Sequence alignment and conservation analysis

The amino acid sequences of Pah1/lipin orthologues were obtained from UniProtKB (accessed October 2026): *Saccharomyces cerevisiae* Pah1 (P32567), *Arabidopsis thaliana* Pah1 (Q9SF47), human lipin-1/2/3 (Q14693, Q92539, Q9BQK8), mouse lipin-1/2/3 (Q91ZP3, Q99PI5, Q99PI4), *Caenorhabditis elegans* Pah1 (Q9XXT5), and *Drosophila melanogaster* phosphatidate phosphatase (F0JAG5). Each orthologous sequence was aligned to *S. cerevisiae* Pah1 as the reference using the UniProt Align tool (https://www.uniprot.org/align). The regions corresponding to the N-terminal amphipathic helix (AH, residues 1–18), the N-Lip domain (residues 19–104), the active-site region containing the catalytic DIDGT motif (residues 398–402), and the region surrounding residue E183 of *S. cerevisiae* Pah1 were extracted for display. Residues were shaded according to the percentage of identity across the sequences shown (100%, ≥80%, and ≥60% identical), with gaps counted as non-matching.

### Statistical and software analysis

All experiments were performed independently at least three times. Data are expressed as the mean ± SEM. Individual data points denote individual cells, while symbols (squares, circles, and triangles) indicate independent biological replicates. Multiple comparisons against the wild-type control were performed using one-way ANOVA, followed by Dunnett’s multiple comparisons test (Figs. 1 and S2). Comparisons between two groups were analysed using two-sided Welch’s t test (Figs. 2b, 4c, 5a, 5b, and S5b). In time-lapse experiments in which the same cells were tracked over time (Fig. 3a and b), differences between conditions at each time point were assessed using paired t tests with Holm’s correction for multiple comparisons, and the overall effects of condition, time, and their interaction were evaluated using two-way repeated-measures ANOVA. Two-sided Welch’s t tests with Holm’s correction were used (Fig. 3c). The co-immunoprecipitation signal in anaphase (Fig. 5c) was quantified relative to the paired metaphase sample of each replicate and analysed using a paired two-tailed t-test on log2-transformed values. A p-value < 0.05 was considered statistically significant (*p<0.05; **p<0.01; ***p<0.001).

The software used for the statistical tests was R v4.4.3. Graphs were generated using BioRender, GIMP2 (RRID: SCR_003182), and assembled using Inkscape (RRID: SCR_014479).

## Data availability

All data are available in the article and its online supplemental material.

## Acknowledgements

We would like to thank the optical microscopy unit of IBV for their support, and all members of the laboratory for their discussions and critical reading of the manuscript. The authors declare no further competing financial interests.

## Funding

The Agencia Estatal de Investigación (AEI) of Ministerio de Ciencia e Innovación (MCIN) funded this work. Grants PID2022-136681NB-I00 funded by MCIN/AEI/10.13039/501100011033 and by “ERDF A way of making Europe”, and a grant CIDEGENT2020/41 funded by Generalitat Valenciana Programa Cidegent to EQ. EQ and MI were supported by Programa Cidegent CIDEGENT2020/41. MI received an EMBO Exchange fellowship for a short-term stay at S. Siniossoglou laboratory. DV was supported by grant BES-2017-080353 funded by MCIN/AEI/10.13039/501100011033 and by the “ESF Investing in your future”. This work was also supported by a Biotechnology and Biological Sciences Research Council (BBSRC) grant [BB/T005610/1] to S. Siniossoglou.

## Author contributions

MC. Ilinca and E. Queralt _Conceptualisation, Visualisation, Writing-original draft. MC. Ilinca, D. Vaquero, P. Lysyganicz, JA. Rodriguez-Rodriguez, S. Siniossoglou and E. Queralt_ Data curation, Formal analysis, Investigation, Methodology, Writing-review & editing. S. Siniossoglou and E. Queralt _Funding acquisition, Project administration, Resources, Supervision and Validation.

---

**Figure S1.**
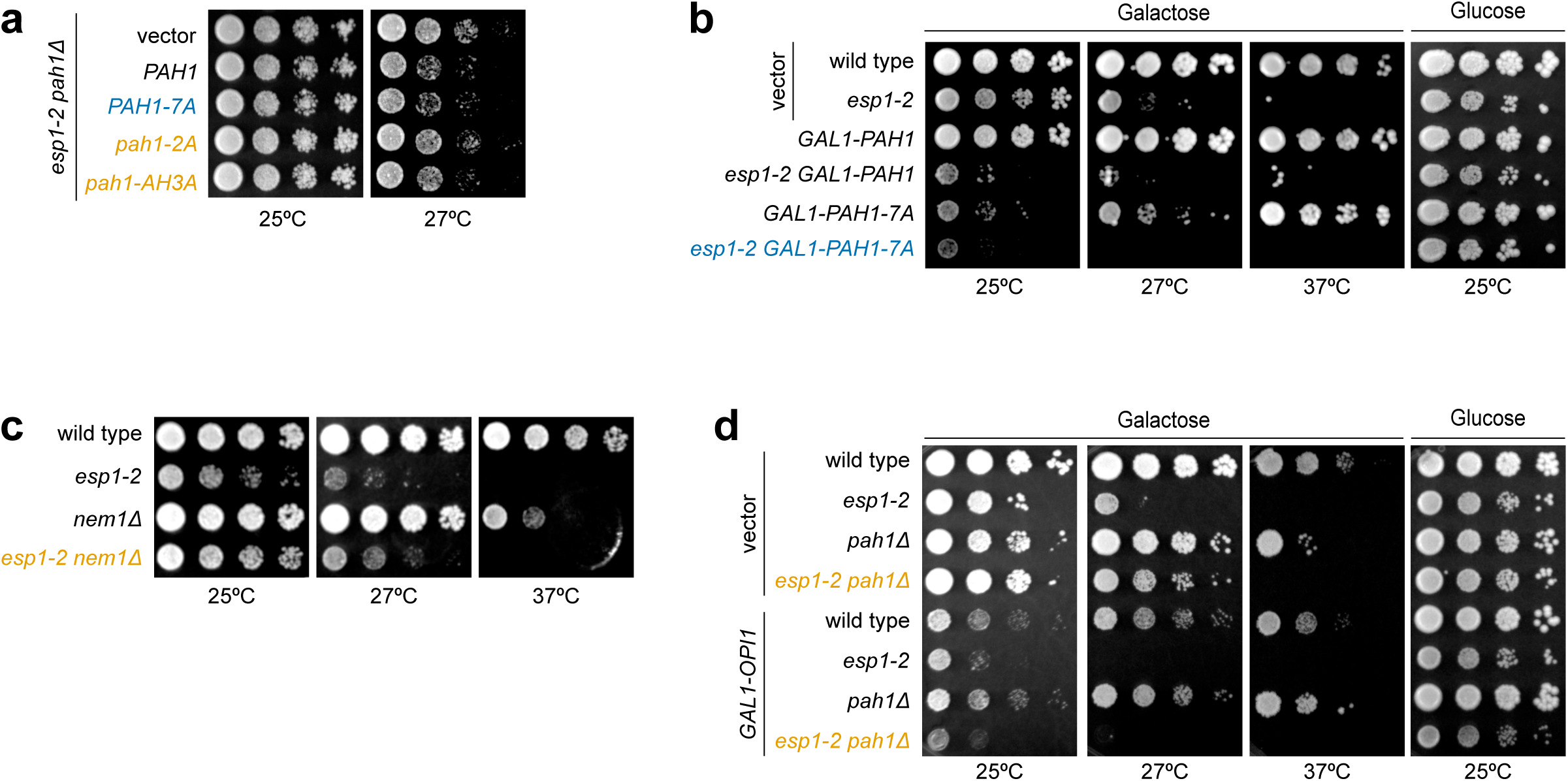
Genetic interactions between the *esp1-2* allele and enzymes of phosphatidic acid (PA) metabolism. Serial dilutions (1/10) of the indicated cells were spotted on YPD or selective minimal medium plates and grown at 25 °C, 27 °C, or 37 °C for 2–3 days. (**a**) Loss-of-function *pah1* alleles partially restore the growth of *esp1-2* cells. Strain *esp1-2 pah1Δ* was transformed with an empty vector (Y2420) or with plasmids carrying *PAH1* (Y2410), *PAH1-7A* (Y2411), *pah1-2A (Y2412),* or *pah1-AH3A* (Y2413). (**b**) Ectopic expression of *PAH1* and of the constitutively active *PAH1-7A* allele increases *esp1-2* lethality. Cells were spotted on glucose- (repressing) and galactose-containing (inducing) plates. Strains WT (Y1965), *esp1-2* (Y1981), p*GAL1-PAH1* (Y1670), *esp1-2* p*GAL1-PAH1* (Y1671), p*GAL1-PAH1-7A* (Y1676) and *esp1-2* p*GAL1-PAH1-7A* (Y1677). (**c**) Deletion of *NEM1* partially suppresses the *esp1-2* phenotype at semi-restrictive temperature. Strains WT (W303), *esp1-2* (E582), *nem1Δ (Y2190),* and *esp1-2 nem1Δ* (Y2202). (**d**) Overexpression of *OPI1* reduces the viability of *esp1-2* cells. Cells were spotted on glucose- and galactose-containing plates. The following strains were transformed with either an empty vector (WT (Y1965), *esp1-2* (Y1981), *pah1Δ* (Y2196), and *esp1-2 pah1Δ* (Y2207)) or a p*GAL1-OPI1* plasmid (WT (Y2139), *esp1-2* (Y2140), *pah1Δ* (Y2143), and *esp1-2 pah1Δ* (Y2152)). Images are representative of at least three independent experiments. Source data are available for this figure: SourceData FS1.

**Figure S2.**
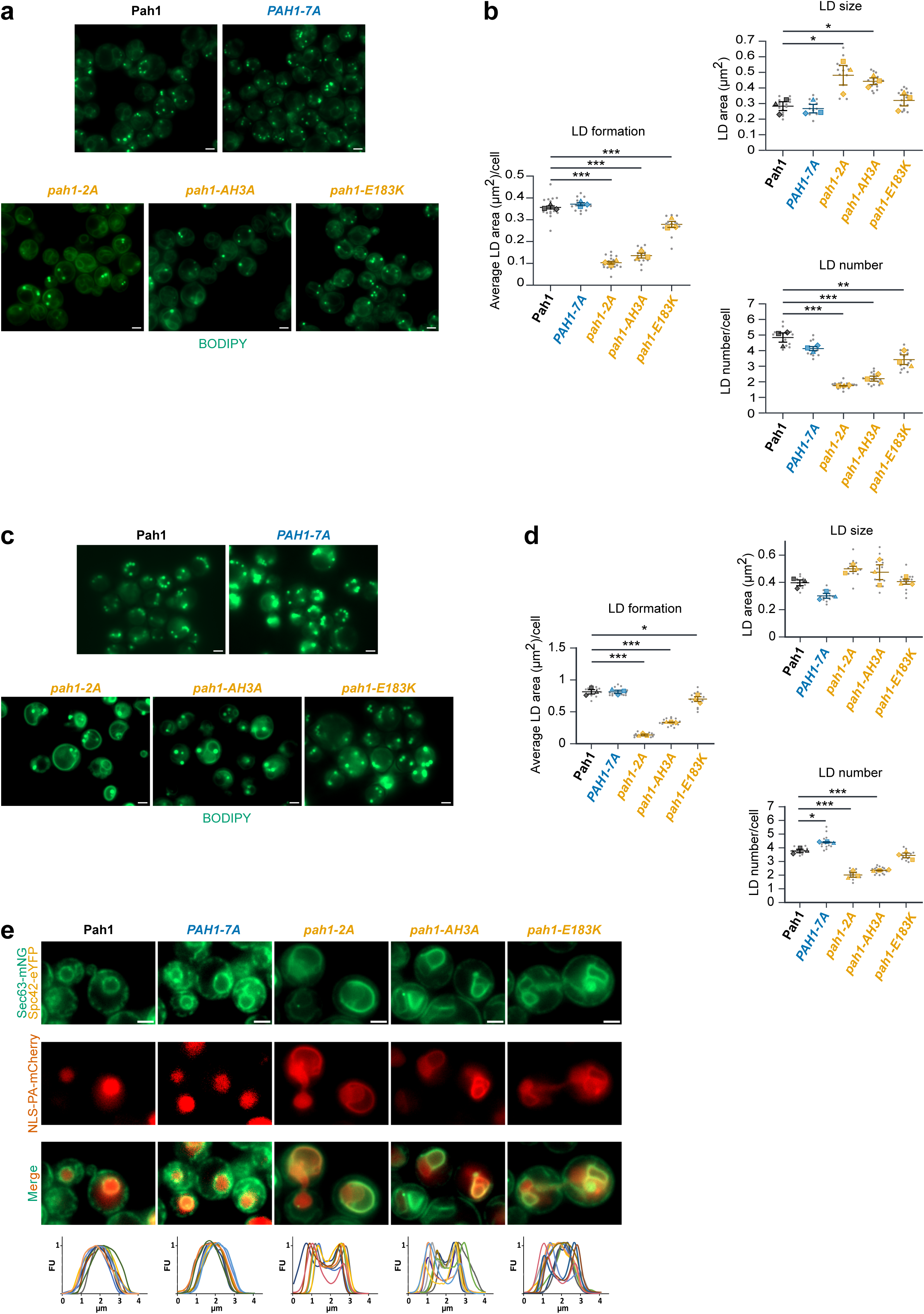
The formation of lipid droplets (LD) is reduced in *pah1-E183K* cells. (**a**) The *pah1-E183K* mutation reduces lipid droplet formation. LD accumulation was analysed in *pah1Δ* cells expressing the indicated *PAH1* alleles after BODIPY 493/503 staining. Strains *PAH1* (Y2328), *PAH1-7A* (Y2329), *pah1-2A* (Y2330), *pah1-AH3A (Y2332),* and *pah1-E183K* (Y2333) were grown at 25 °C in minimal medium to the exponential phase and examined using epifluorescence microscopy. Images are representative of at least three independent experiments. Scale bar, 2 μm. (**b**) Quantification of the average lipid droplet area per cell (LD formation), area of individual lipid droplets (LD size), and number of lipid droplets per cell (LD number) is shown. At least three independent fields (grey dots) were analysed for each strain and biological replicate. Each data point represents one independent biological replicate (n = 3). Means and SEMs of three independent replicates are shown. Differences between each mutant and the Pah1 control were evaluated using one-way ANOVA, followed by Dunnett’s multiple comparisons test. Statistical significance: *p<0.05; **p<0.01; ***p<0.001. (**c**) The *pah1-E183K* mutation leads to the loss of Pah1 function during the post-diauxic shift (PDS). The strains *PAH1* (Y2328), *PAH1-7A* (Y2329), *pah1-2A* (Y2330), *pah1-AH3A* (Y2332), and *pah1-E183K* (Y2333) were cultivated at 25 °C in minimal medium until they reached the PDS phase (OD₆₀₀ = 2.5-6) and subsequently analysed using epifluorescence microscopy. Lipid droplet (LD) accumulation was assessed using BODIPY 493/503 staining, and representative images from three independent biological replicates are presented. Scale bar, 2 μm. (**d**) Quantification of the average lipid droplet area per cell (LD formation), area of individual lipid droplets (LD size), and number of lipid droplets per cell (LD number) is shown. Each data point corresponds to an independent biological replicate (n = 3). Means and SEMs of three independent replicates are reported. Differences between each mutant and the Pah1 control were assessed using one-way ANOVA, followed by Dunnett’s multiple comparisons test. Statistical significance: *p<0.05; ***p<0.001. (**e**) The aberrant NE/ER morphology of the *pah1-E183K* mutant is associated with an increase in phosphatidic acid (PA) at the nuclear membrane. Cells expressing the PA sensor (*NLS-OPI1-Q2-*mCherry), nuclear membrane marker *SEC63-*mNG, and spindle pole body marker *SPC42*-eYFP are shown. Strains *PAH1* (Y2337), *PAH1-7A* (Y2338), *pah1-2A* (Y2336), *pah1-AH3A* (Y2354) and *pah1-E183K* (Y2355). Images are representative of at least three independent experiments. Scale bar, 2 μm. Plots were generated from line-scan analyses of the red fluorescence channel across the nucleus in 100 randomly selected cells from each strain. FU, arbitrary fluorescence units. Source data are available for this figure: SourceData FS2.

**Figure S3.**
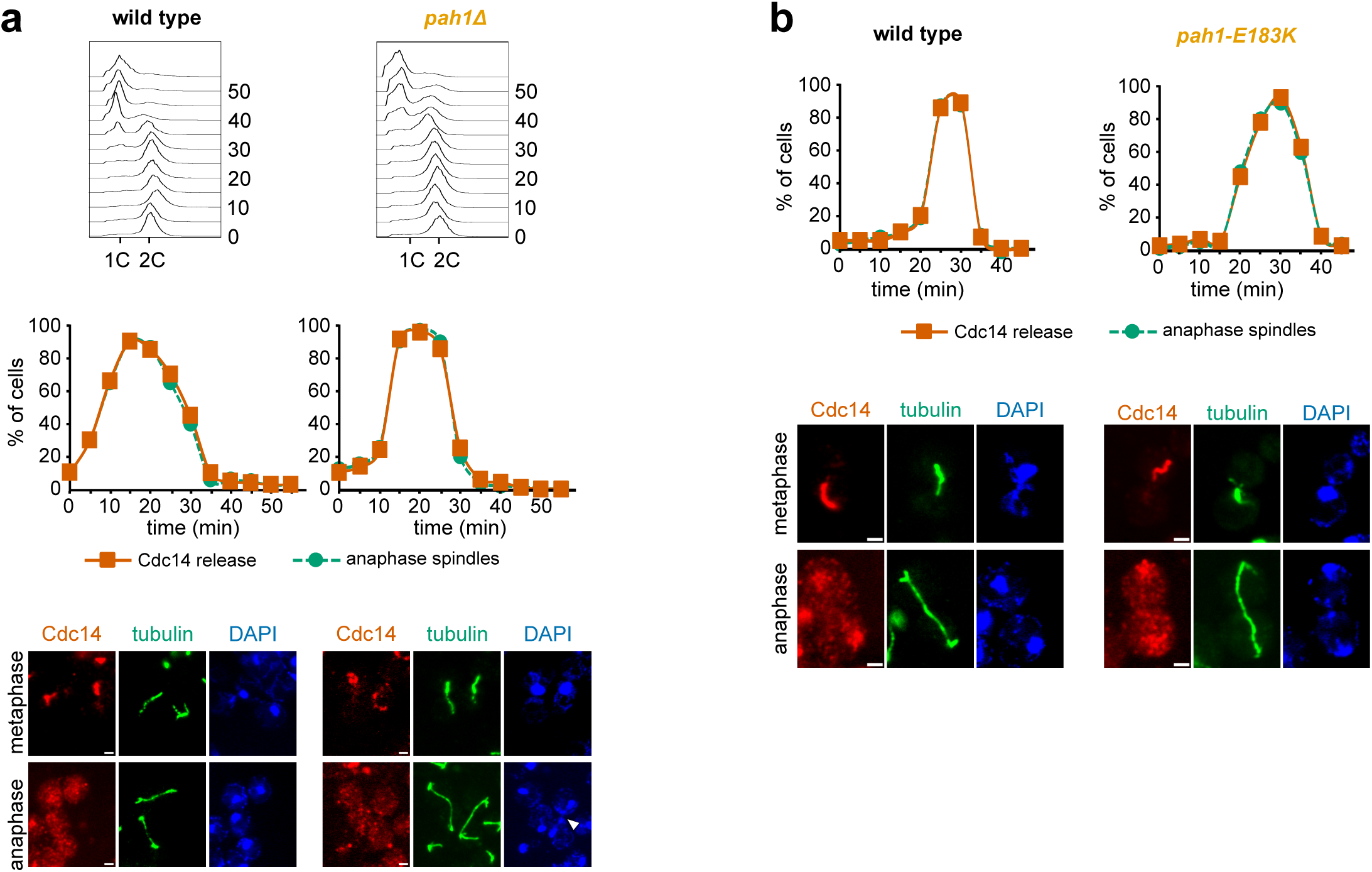
The *pah1* mutants display mitotic spindle elongation and Cdc14 release kinetics comparable to those of the wild-type strain. (**a**) The *pah1Δ* mutant displays defective mitotic progression. The strains WT (Y638) and *pah1Δ* (Y1812) were arrested in metaphase and released into anaphase by Cdc20 depletion and re-introduction. At least 100 cells were scored at each time point (orange squares, Cdc14 release; green circles, anaphase spindles). White arrowheads indicate defects in DNA segregation during mitosis. Results are representative of at least three independent experiments. Scale bar, 2 μm. (**b**) Strains WT (Y2104) and *pah1-E183K* (Y2159) were arrested in metaphase by Cdc20 depletion and synchronously released into anaphase. Samples were collected every 5 min and analysed using indirect immunofluorescence. The upper panels show the quantification of cells with an elongated mitotic spindle (anaphase spindles) and Cdc14 release from the nucleolus. At least 100 cells were scored at each time point. The lower panels show representative images of mitotic spindle elongation (tubulin, green), Cdc14 localisation (red), and nuclear staining (DAPI, blue) during metaphase and anaphase. Images are representative of at least three independent experiments. Scale bar, 2 μm. Source data are available for this figure: SourceData FS3.

**Figure S4.**
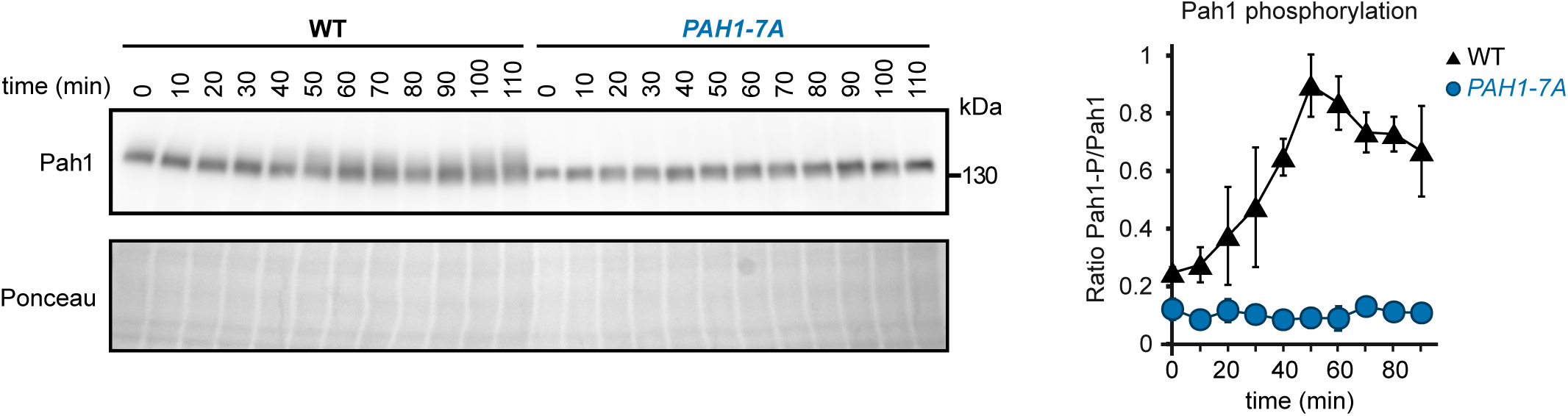
The *PAH1-7A* mutant protein does not undergo phosphorylation during mitosis. Cells lacking *PAH1* (*pah1Δ*) were transformed with YCplac33 plasmids containing either HA-tagged *PAH1* (Y2349) or the *PAH1-7A* (Y2350) allele. These cells were arrested in the G1 phase by the addition of α-factor and subsequently released synchronously into the cell cycle. Samples were collected at 10-min intervals. Pah1 was detected via western blotting using an α-HA antibody, with Ponceau S staining serving as a loading control. The blots presented are representative of at least three independent experiments. The phosphorylation of Pah1 was quantified by calculating the Pah1-P/Pah1 ratio. The graph shows the mean ± SEM of three biological replicates. Source data are available for this figure: SourceData FS4.

**Figure S5.**
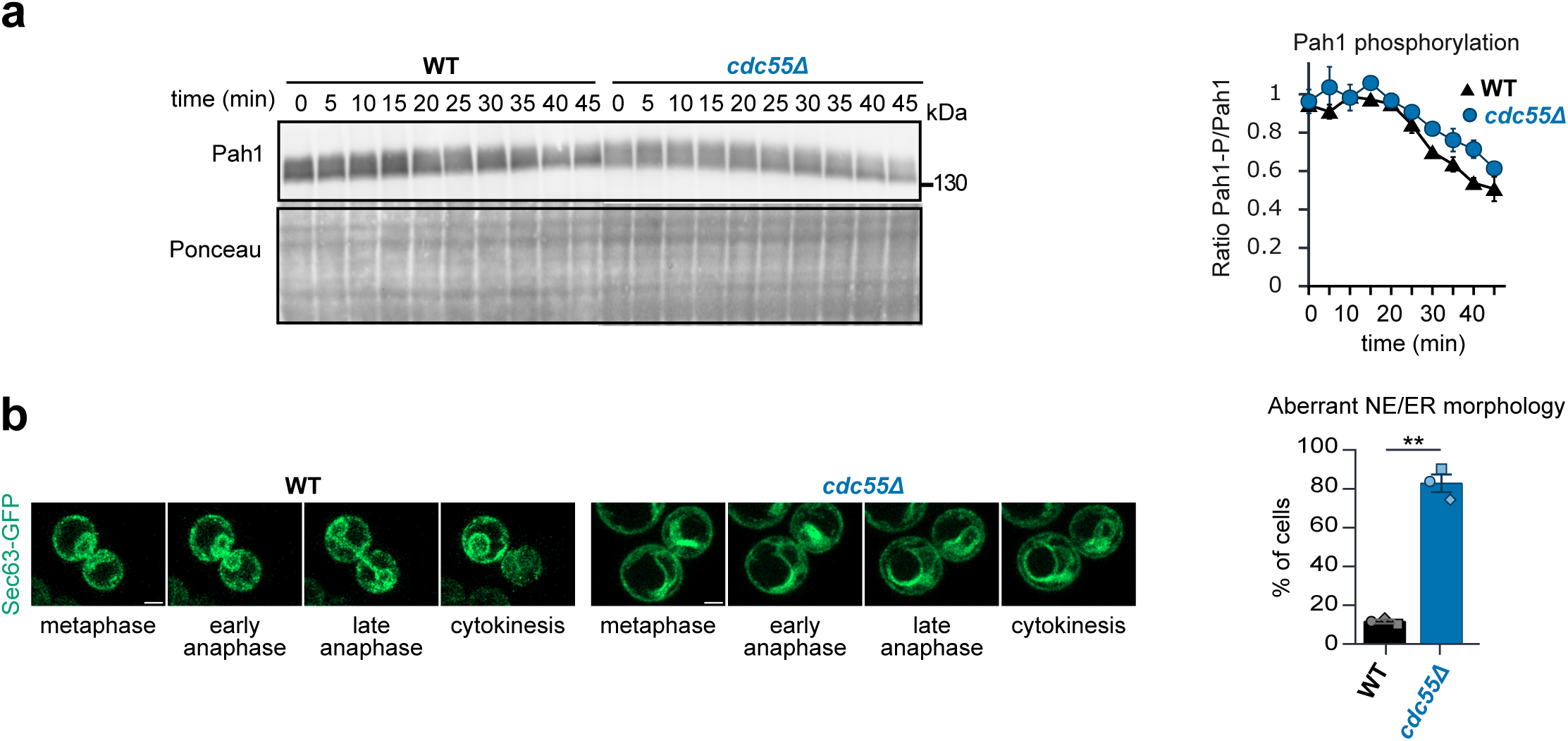
Cdc55 contributes to nuclear membrane deformation. (**a**) Phosphorylation of Pah1 remains unaffected in the absence of Cdc55. Wild-type (WT, Y2104) and *cdc55Δ* (Y2180) cells, both expressing HA-tagged endogenous Pah1, were arrested at metaphase through Cdc20 depletion and subsequently released synchronously into anaphase. Samples were collected at 5-minute intervals. Pah1 was identified via western blotting using an α-HA antibody, with Ponceau S staining serving as a loading control. The phosphorylation of Pah1 was quantified by calculating the Pah1-P/Pah1 ratio, with values normalised to the maximum value observed in each respective strain. The graphs present the mean ± SEM from three biological replicates. (**b**) Aberrant nuclear morphology was observed in the absence of Cdc55. Wild-type (Y2573) and *cdc55Δ* (Y2344) cells, with *SEC63* tagged with GFP, were examined using in vivo confocal fluorescence microscopy equipped with an Airyscan 2 detector. Images were captured at 2-minute intervals. The images presented are representative of at least three independent experiments. The scale bar represents 2 μm. The percentage of cells exhibiting nuclear deformation was quantified across three independent biological replicates. Graphs represent the mean ± SEM. Statistical differences were evaluated using a two-sided Welch’s t-test. Statistical significance: **p<0.01. Source data are available for this figure: SourceData FS5.

**Table S1.** *Saccharomyces cerevisiae* strains used in this study.

| **Strain** | **Genotype** |
|---|---|
| Y582 | *MATα esp1-2* |
| Y638 | *MATa GAL1-CDC20::LEU2* |
| Y699 | *MATa ade2-1 trp1-1 can1-100 leu2-3,112 his3-11,15 ura3 GAL psi+* |
| Y844 | *MATα cdc55Δ::kanMX4* |
| Y1670 | *MATa* YEplac181-*GAL1/10-PAH1* |
| Y1671 | *MATa esp1-2* YEplac181-*GAL1/10-PAH1* |
| Y1676 | *MATa* YEplac181-*GAL1/10-PAH1-7A* |
| Y1677 | *MATa esp1-2* YEplac181-*GAL1/10-PAH1-7A* |
| Y1686 | *MATa esp1-2 GAL1-CDC20::LEU2* |
| Y1693 | *MATa esp1-2 pah1-E183K* |
| Y1699 | *MATα pah1-E183K* |
| Y1812 | *MATa pah1Δ::URA3 GAL1-CDC20::LEU2* |
| Y1915 | *MATα pah1Δ::TRP1 CDC14-9Pk::kanMX4* |
| Y1965 | *MATa* YEplac181 |
| Y1981 | *MATa esp1-2* YEplac181 |
| Y2030 | *MATa esp1-2 pah1Δ::URA3 GAL1-CDC20::LEU2* |
| Y2071 | *MATa esp1-2 MET3-3HA-CDC20::LEU2 SEC63-GFP::URA3* |
| Y2073 | *MATα MET3-3HA-CDC20::LEU2 SEC63-GFP::URA3* |
| Y2104 | *MATa PAH1-6HA::HIS5 MET3-3HA-CDC20::LEU2* |
| Y2114 | *MATa esp1-2 PAH1-6HA::HIS5 MET3-3HA-CDC20::LEU2* |
| Y2139 | *MATa* YEplac181-*GAL1/10-OPI1* |
| Y2140 | *MATa esp1-2* YEplac181-*GAL1/10-OPI1* |
| Y2143 | *MATa pah1Δ::TRP1* YEplac181-*GAL1/10-OPI1 CDC14-9Pk::kanMX4* |
| Y2148 | *MATα esp1-2 pah1Δ::TRP1 MET3-3HA-CDC20::LEU2 SEC63-GFP::URA3* |
| Y2152 | *MATα esp1-2 pah1Δ::TRP1* YEplac181-*GAL1/10-OPI1* |
| Y2159 | *MATα pah1-E183K-6HA::HIS MET-CDC20::LEU2* |
| Y2169 | *MATa cdc14-3 PAH1-6HA::HIS5 MET3-3HA-CDC20::LEU2* |
| Y2170 | *MATα cdc28Δ::cdc28-as1 PAH1-6HA::HIS5 MET3-3HA-CDC20::LEU2* |
| Y2180 | *MATα cdc55Δ::kanMX4 PAH1-6HA::HIS5 MET3-3HA-CDC20::TRP1* |
| Y2190 | *MATa nem1Δ::HIS3* |
| Y2196 | *MATα pah1Δ::TRP1* YEplac181 |
| Y2202 | *MATa esp1-2 nem1Δ::HIS3* |
| Y2207 | *MATα esp1-2 pah1Δ::TRP1* YEplac181 |
| Y2239 | *MATa pah1Δ::TRP1 SPC42-EYFP::HIS* |
| Y2240 | *MATa esp1-2 pah1Δ::TRP1 SPC42-EYFP::HIS* |
| Y2323 | *MATα esp1-2 pah1Δ::TRP1 SEC63-mNeonGreen::KanmX PUS1-mcherry::HIS* YCplac111-*PAH1* |
| Y2324 | *MATα esp1-2 pah1Δ::TRP1 SEC63-mNeonGreen::KanmX PUS1-mcherry::HIS* YCplac111-*PAH1-7A* |
| Y2325 | *MATα esp1-2 pah1Δ::TRP1 SEC63-mNeonGreen::KanmX PUS1-mcherry::HIS* YCplac111-*pah1-2D* |
| Y2326 | *MATα esp1-2 pah1Δ::TRP1 SEC63-mNeonGreen::KanmX PUS1-mcherry::HIS* YCplac111-*pah1-AH3A* |
| Y2327 | *MATα esp1-2 pah1Δ::TRP1 SEC63-mNeonGreen::KanmX PUS1-mcherry::HIS* YCplac111-*pah1-E183K* |
| Y2328 | *MATa pah1Δ::TRP1 SPC42-EYFP::HIS3 SEC63-mNeonGreen::kanMX4* YCplac111-*PAH1* |
| Y2329 | *MATa pah1Δ::TRP1 SPC42-EYFP::HIS3 SEC63-mNeonGreen::kanMX4* YCplac111-*PAH1-7A* |
| Y2330 | *MATa pah1Δ::TRP1 SPC42-EYFP::HIS3 SEC63-mNeonGreen::kanMX4* YCplac111-*pah1-2A* |
| Y2332 | *MATa pah1Δ::TRP1 SPC42-EYFP::HIS3 SEC63-mNeonGreen::kanMX4* YCplac111-*pah1-AH3A* |
| Y2333 | *MATa pah1Δ::TRP1 SPC42-EYFP::HIS3 SEC63-mNeonGreen::kanMX4* YCplac111-*pah1-E183K* |
| Y2336 | *MATa pah1Δ::TRP1 SPC42-EYFP::HIS3 SEC63-mNeonGreen::kanMX4* pRS316-*NLS-OPI1-Q2-mCherry* YCplac111-*pah1-2A* |
| Y2337 | *MATa pah1Δ::TRP1 SPC42-EYFP::HIS3 SEC63-mNeonGreen::kanMX4* pRS316-*NLS-OPI1-Q2-mCherry* YCplac111-*PAH1* |
| Y2338 | *MATa pah1Δ::TRP1 SPC42-EYFP::HIS3 SEC63-mNeonGreen::kanMX4* pRS316-*NLS-OPI1-Q2-mCherry* YCplac111-*PAH1-7A* |
| Y2343 | *MATα cdc28Δ::cdc28-as1 PAH1-6HA::HIS5 MET3-3HA-CDC20::LEU2* YCplac33-*SEC63-GFP* |
| Y2344 | *MATα cdc55Δ::kanMX4 MET3-3HA-CDC20::TRP1 PAH1-6HA::HIS5* YCplac33-*SEC63-GFP* |
| Y2349 | *MATa pah1Δ::TRP1 SEC63-mNeonGreen::kanMX4* YCplac33-*PAH1-3HA* |
| Y2350 | *MATa pah1Δ::TRP1 SEC63-mNeonGreen::kanMX4* YCplac33-*PAH1-7A-3HA* |
| Y2353 | *MATa esp1-2 pah1Δ::TRP1* YCplac33-*PAH1-3HA SEC63-mNeonGreen::kanMX4* |
| Y2354 | *MATa pah1Δ::TRP1 SPC42-EYFP::HIS3 SEC63-mNeonGreen::kanMX4* pRS316-*NLS-OPI1-Q2-mCherry* YCplac111-*pah1-AH3A* |
| Y2355 | *MATa pah1Δ::TRP1 SPC42-EYFP::HIS5 SEC63-mNeonGreen::kanMX4* pRS316-*NLS-OPI1-Q2-mCherry* YCplac111-*pah1-E183K* |
| Y2356 | *MATa pah1Δ::TRP1 SPC42-EYFP::HIS3 SEC63-mNeonGreen::kanMX4* YCplac111-*PUS1-RFP* YCplac33-*PAH1-3HA* |
| Y2357 | *MATa pah1Δ::TRP1 SPC42-EYFP::HIS3 SEC63-mNeonGreen::kanMX4* YCplac111-*PUS1-RFP* YCplac33-*PAH1-7A-3HA* |
| Y2358 | *MATa pah1Δ::TRP1 SEC63-mNeonGreen::kanMX4* pRS313-*NOP1-PUS1-mCherry* YCplac111-*PAH1* |
| Y2359 | *MATa pah1Δ::TRP1 SEC63-mNeonGreen::kanMX4* pRS313-*NOP1-PUS1-mCherry* YCplac111-*PAH1-7A* |
| Y2360 | *MATa pah1Δ::TRP1 SEC63-mNeonGreen::kanMX4* pRS313-*NOP1-PUS1-mCherry* YCplac111-*pah1-AH3A* |
| Y2361 | *MATa pah1Δ::TRP1 SEC63-mNeonGreen::kanMX4* pRS313-*NOP1-PUS1-mCherry* YCplac111-*pah1-E183K* |
| Y2364 | *MATa pah1Δ::TRP1 SEC63-mNeonGreen::kanMX4* pRS313-*NOP1-PUS1-mCherry* YCplac111-*pah1-2A* |
| Y2366 | *MATa pah1Δ::TRP1 SPC42-EYFP::HIS3 SEC63-mNeonGreen::kanMX4* YCplac111-*PUS1-RFP* YCplac33-*pah1-2A-3HA* |
| Y2367 | *MATa pah1Δ::TRP1 SPC42-EYFP::HIS3 SEC63-mNeonGreen::kanMX4* YCplac111-*PUS1-RFP* YCplac33-*pah1-AH3A-3HA* |
| Y2368 | *MATa pah1Δ::TRP1 SPC42-EYFP::HIS3 SEC63-mNeonGreen::kanMX4* YCplac111-*PUS1-RFP* YCplac33-*pah1-E183K-3HA* |
| Y2378 | *MATa pah1Δ::TRP1 SEC63-mNeonGreen::kanMX4* pRS313-*NOP1-PUS1-mCherry* |
| Y2379 | *MATa esp1-2 pah1Δ::TRP1 SEC63-mNeonGreen::KanmX* pRS313-*Pus1-ONp-Cherry::HIS3* |
| Y2410 | *MATa esp1-2 pah1Δ::TRP1 SPC42-EYFP::HIS SEC63-mNeonGreen::KanmX* YCplac111-*PAH1* |
| Y2411 | *MATa esp1-2 pah1Δ::TRP1 SPC42-EYFP::HIS SEC63-mNeonGreen::KanmX* YCplac111-*PAH1-7A* |
| Y2412 | *MATa esp1-2 pah1Δ::TRP1 SPC42-EYFP::HIS SEC63-mNeonGreen::KanmX* YCplac111-*pah1-2A* |
| Y2413 | *MATa esp1-2 pah1Δ::TRP1 SPC42-EYFP::HIS SEC63-mNeonGreen::KanmX* YCplac111-*pah1-AH3A* |
| Y2420 | *MATa esp1-2 pah1Δ::TRP1 SPC42-EYFP::HIS3 SEC63-mNeonGreen::kanMX4* YCplac111 |
| Y2430 | *MATα cdc55Δ::kanMX4 pah1Δ::TRP1 SPC42-EYFP::HIS3* |
| Y2503 | *MATa esp1-2 GAL-FLAG-ESP1-CBD::TRP1(x6) SEC63-mNeonGreen::kanMX4 SPC42-EYFP::HIS3* |
| Y2508 | *MATa esp1-2 pah1Δ::TRP1 GAL-FLAG-ESP1-CBD::TRP1(x6) MET3-3HA-CDC20::LEU2* YCplac33-*PAH1-3HA* |
| Y2515 | *MATa esp1-2 pah1Δ::TRP1* YCplac33-*PAH1-3HA Gal-FLAG-ESP1-CBD(C1531A)::TRP1 (x6-8) SPC42-EYFP::HIS3 SEC63-mNeonGreen::kanMX4 MET3-3HA-CDC20::LEU2* |
| Y2516 | *MATα esp1-2 Gal-FLAG-ESP1-CBD(C1531A)::TRP1 (x6-8) SPC42-EYFP::HIS3 SEC63-mNeonGreen::kanMX4* YCplac33-*Pus1-mCherry MET3-3HA-CDC20::LEU2* |
| Y2519 | *MATa esp1-2 GAL-FLAG-ESP1-CBD::TRP1(x6) SEC63-mNeonGreen::KanmX SPC42-EYFP::HIS MET-CDC20::LEU2* |
| Y2520 | *MATa PAH1-6HA::HIS GAL-CDC14-9Myc::URA3 MET-Cdc20::LEU2* |
| Y2535 | *MATa pah1Δ::TRP1 SEC63-mNeonGreen::kanMX4 MET3-3HA-CDC20::LEU2* YCplac33-*PAH1-3HA* |
| Y2536 | *MATa esp1-2 GAL-FLAG-ESP1-CBD::TRP1(x6) SEC63-mNeonGreen::kanMX4 SPC42-EYFP::HIS3 MET3-3HA-CDC20::LEU2* YCplac33-*PUS1-mCherry* |
| Y2555 | *MATa cdc14-3 PAH1-6HA::HIS3 SEC63-mNeonGreen::kanMX4 SPC42-EYFP::HIS3 MET3-3HA-CDC20::LEU2* |
| Y2556 | *MATa SPC42-EYFP::HIS3 SEC63-mNeonGreen::kanMX4 GAL-CDC14-9Myc::URA3 MET3-3HA-CDC20::LEU2* |
| Y2573 | *MATα MET3-CDC20::LEU2* YCplac33-*URA3-SEC63-GFP* |
| Y2577 | *MATa SEC63-mNeonGreen::kanMX4 SPC42-EYFP::HIS3 MET3-3HA-CDC20::LEU2* |
| Y2602 | *MATa CDC14-18myc-HIS3 MET-HA3-CDC20::LEU2* YCplac33-*PAH1-3HA* |

**Table S2.** Plasmids used in this study.

| **Plasmid** | **Vector backbone** | **Insert / description** |
|---|---|---|
| D4 | YCplac111 | *Empty vector* |
| D7 | YEplac181 | *Empty vector* |
| D109 | pYI22 | *GAL1-CDC20* |
| D477 | YEplac181 | *GAL1/10-PAH1* |
| D479 | YEplac181 | *GAL1/10-PAH1-7A* |
| D596 | YEplac181 | *GAL1/10-OPI1* |
| D604 | YCplac111 | *PUS1-RFP* |
| D613 | pRS316 | *NLS-Q2-mCherry* |
| D633 | pRS313 | *pNOP1-PUS1-mCherry* |
| D634 | YCplac111 | *PAH1* |
| D635 | YCplac111 | *PAH1-7A* |
| D636 | YCplac111 | *pah1-2A* |
| D637 | YCplac111 | *pah1-AH3A* |
| D638 | YCplac111 | *pah1-E183K (subcloned from YCplac33-pah1-E183K into* YCplac111 *via KpnI/SphI)* |
| D641 | YCplac33 | *PUS1-mCherry* |
| D642 | YCplac33 | *PAH1-3HA* |
| D643 | YCplac33 | *PAH1-7A-3HA* |
| D644 | YCplac33 | *pah1-2A-3HA* |
| D645 | YCplac33 | *pah1-AH3A-3HA* |
| D646 | YCplac33 | *pah1-E183K-3HA* |

